# Characterizing the quality control events of mistargeted mitochondrial outer membrane proteins at the ER

**DOI:** 10.64898/2026.12.18.775080

**Authors:** Alexandra-Teodora Szabo, Georg Bossenz, Janis Diller, Janine Kirstein, Doron Rapaport

**Author notes:** To whom correspondence should be addressed: Interfaculty Institute of Biochemistry, University of Tübingen, Auf der Morgenstelle 34, 72076 Tübingen, Germany.

## Abstract

Correct protein targeting is required for organellar proteomic identity. When targeting fails, eukaryotic cells employ counteracting mechanisms, and the ER is emerging as a key quality control hub for mislocalized mitochondrial proteins. How these proteins are handled at the ER remains currently unclear. We investigated the roles of the P5A-ATPase Spf1, the J-domain protein Djp1 (and specially its Lys37 residue), and ERAD in the fate of mislocalized outer mitochondrial membrane proteins like Mim1 and Fis1. Our findings suggest that both proteins are differentially processed by ER quality control factors. Both proteins can be N-glycosylated and even integrated into the ER membrane. Mim1 is also subject to O-mannosylation, making it the first identified non-ER substrate of this modification. In summary, our findings suggest that the ER processes mislocalized mitochondrial proteins in different ways, variably modifies them, and then targets them for ERAD.

## Introduction

Mitochondria are essential organelles that fulfill critical roles in cellular energy production, lipid biosynthesis, iron-sulfur cluster assembly, calcium homeostasis and apoptosis. Despite possessing their own genome, mitochondria rely almost entirely on nuclear-encoded proteins for their function: approximately 1,000 proteins in *Saccharomyces cerevisiae* (*S. cerevisiae*) and 1,500 in humans must be synthesized in the cytosol and imported post- or co-translationally into the organelle ^1–3^. This import process is mediated by a set of dedicated translocation machineries. The translocase of the outer membrane (TOM) serves as the primary entry gate and downstream complexes sort precursors to their correct sub-compartment depending on the nature of their targeting and sorting signals ^2,4^. Failure to correctly target newly synthesized mitochondrial proteins bears multiple risks as accumulation of mislocalized proteins in the cytosol or at the membrane of other organelles can lead to protein aggregation and proteotoxic stress, contributing to the pathogenesis of neurodegenerative diseases such as Parkinson’s, Alzheimer’s and Huntington’s disease ^5,6^.

To safeguard against mistargeting events, cells have evolved an elaborate network of protein quality control systems. Each organelle relies on its own surveillance machinery, but these systems are increasingly understood to act in a coordinated, inter-organellar manner. At mitochondria, the AAA-ATPase Msp1 (ATAD1 in mammals) removes incorrectly inserted proteins from the outer mitochondrial membrane (OMM), allowing either their retargeting or degradation via the ubiquitin-proteasome pathway ^7,8^.

Among the substrates of Msp1 are tail-anchored (TA) proteins that carry a single C-terminal transmembrane domain (TMD) flanked by positively charged residues. The insertion of these proteins into the OMM occurs through either a spontaneous, insertase-independent mechanism that is particularly prone to error ^9–12^ or in a process mediated by the MIM complex ^12,13^. The fidelity of TA protein targeting is therefore critically dependent on surveillance mechanisms that detect and correct mistargeting events.

The correct targeting of OMM proteins is not regulated only at the level of the mitochondria but also at the endoplasmic reticulum (ER) that emerges as a central hub in the quality control of mitochondrial precursors. When mitochondrial proteins fail to reach their correct destination, a fraction of those proteins can aberrantly associate with the ER membrane. These mistargeted proteins can be either rerouted to mitochondria with the help of the ER-SURF pathway^21^ or removed through the ER-associated degradation (ERAD) pathway, which retrotranslocates aberrant proteins to the cytosol for ubiquitination and subsequent proteasomal degradation. ERAD is organized into three functionally distinct branches: ERAD-L, ERAD-M and ERAD-C, depending on the location of the lesion (lumen, membrane, or cytosol, respectively), and relies on the E3 ubiquitin ligases Hrd1 and Doa10 as central effectors, with the AAA-ATPase Cdc48 providing the extraction force for membrane-embedded substrates ^14^. Complementing this degradative arm, the P5A-ATPase Spf1 actively extracts misinserted proteins from the ER membrane, and its deletion has been shown to result in the accumulation of mitochondrial TA proteins at the ER surface ^8,15,16^. Among those is the OMM TA protein, Fis1, which mediates mitochondrial fission ^17^ that was reported to mislocalize to the ER in *spf1Δ* cells ^15,17^.

An additional factor of mitochondrial proteostasis is the J-domain protein Djp1 ^18^. This J-domain protein harbors an N-terminal J-domain containing the conserved HPD motif required for stimulating Hsp70 ATPase activity, and a C-terminal DnaJ-X domain implicated in substrate interaction ^19–21^. Djp1 has been proposed to support the retrieval of mitochondrial precursors from the ER surface and their delivery to mitochondria in the context of the ER-SURF pathway ^21^. Additionally, it has been linked to the biogenesis of Mim1, a core subunit of the MIM complex, and to interact directly with the mitochondrial receptor Tom70 ^18,22,23^. The MIM complex, comprising Mim1 and Mim2, is responsible for the insertion of α-helical OMM proteins, and its substrates include components of the TOM complex itself ^24,25^. Interestingly, overexpression of GFP-Mim1 has previously been shown to result in its partial mislocalization to the ER, making it a tractable model substrate for studying the fate of OMM proteins that fail to reach mitochondria ^26^.

Despite the significant progress made in understanding the quality control processes governing OMM protein biogenesis, several important questions remain unanswered. In particular, it is still unclear whether mis-targeted OMM proteins become integrated into the ER membrane, whether their removal from the membrane involves ERAD, and whether all mis-targeted OMM proteins are subjected to the same fate.

In this study, we use Mim1 and Fis1 as model substrates to investigate the fate of OMM proteins when their mitochondrial import is compromised. We characterize the extent to which these proteins integrate into the ER membrane and examine the contribution of Djp1, Spf1, and ERAD components to their clearance. We further provide mechanistic insight by mutating functional sites of Djp1. Together, our findings provide new insight into how the ER quality control machinery handles mistargeted mitochondrial proteins.

## Results

### Spf1 influences the ER distribution of Fis1

Owing to the presence of multiple chaperones on its surface and distinct quality control pathways, the ER can either facilitate the rescue of mislocalized precursors or target them for degradation ^27^. To investigate this interplay, we initially focused on the tail-anchored protein Fis1, which localizes to either the outer mitochondrial membrane or peroxisomal membrane. Fis1 has previously been reported to mislocalize to the ER in the absence of the dislocase Spf1^15^.

To examine its behavior in more detail, we used a mCherry-Fis1 construct and first assessed its functionality by overexpressing it in a *fis1Δ* strain (Fig. 1A). Since deletion of *FIS1* is known to disrupt mitochondrial morphology due to its role in mitochondrial fission ^17^, restoration of a WT-like mitochondrial morphology would indicate that the tagged construct is functional. Fluorescence microscopy showed that overexpression of mCherry-Fis1 restored mitochondrial morphology to a WT-like phenotype (Fig. 1A), supporting the functionality of the construct. Next, we set out to determine the localization of this construct upon deletion of various ER-related quality control factors. For that, we expressed mCherry-Fis1 in the single deletion strains of *DJP1*, *SPF1*, and *EMA19* as well as in strains with combination of double and triple deletion of these proteins. The deletion of *EMA19* was included in our investigations since this ER protein was reported to facilitate, by an unknown mechanism, the degradation of nonimported mitochondrial precursor proteins ^28^. We verified that the cellular levels of mCherry-Fis1 are similar in all the inspected strains (Fig. 1B).

**Figure 1.**
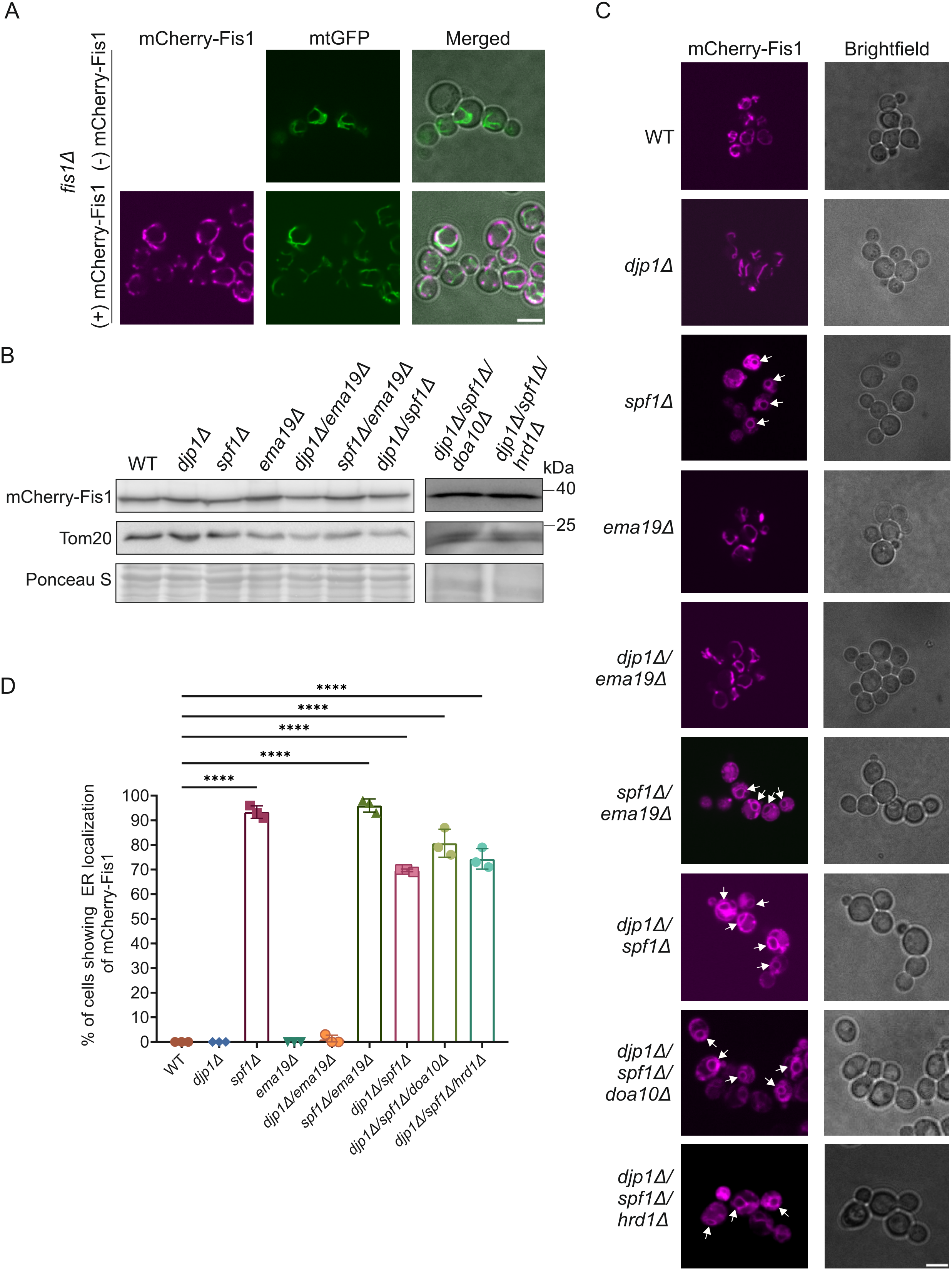
Loss of Spf1 leads to pronounced mislocalization of Fis1 to the ER. **(A)** *fis1Δ* cells expressing mitochondria-targeted GFP (mtGFP) were transformed with either an empty plasmid or a plasmid encoding mCherry-Fis1. Cells were analyzed by fluorescence microscopy, and a representative image is shown. Scale bar, 5 μm. **(B)** Whole-cell lysates of the indicated strains overexpressing mCherry-Fis1 were analyzed by SDS-PAGE and immunoblotting using antibodies against either Fis1 or Tom20. Tom20 and Ponceau S staining served as loading controls. **(C)** Cells of the indicated strains overexpressing mCherry-Fis1 were analyzed by fluorescence microscopy. Representative images are shown. Typical perinuclear ER structures are indicated by arrowheads. Scale bar, 5 μm. **(D)** Quantification of the percentage of cells with ER localized mCherry-Fis1 in the strains shown in (C). Data show mean ± SD from three independent biological replicates with at least 100 cells analyzed per replicate.

To analyze the subcellular localization of mCherry-Fis1 in the different deletion backgrounds, we imaged the cells by fluorescence microscopy (Fig. 1C). Mistargeting to the ER is easily visible via staining of the typical peri-nuclear ER structures (Fig. 1C, arrowheads). Notably, mCherry-Fis1 vastly mislocalized to the ER in all strains deleted for *SPF1*, although to varying extents (Fig. 1C, D). The highest degree of mislocalization was observed in *spf1Δ* and *spf1Δ/ema19Δ* strains, in which approximately 90% of cells showed ER localization of the tagged protein. Notably, the combined deletion of *DJP1* in addition to *SPF1* (*djp1Δ/spf1Δ* strain) partially rescued the mistargeting to approximately 70% of cells. The additional deletion of key components of ERAD, like either *DOA10 or HRD1*, resulting in triple deletion strains *djp1Δ/spf1Δ*/*doa10Δ* or *djp1Δ/spf1Δ*/*hrd1Δ,* respectively, appeared to moderately increase the fraction of cells showing mislocalized mCherry-Fis1 in comparison to *djp1Δ/spf1Δ* (Fig. 1D). We conclude that Spf1 seems to be the major quality control factor that regulates the amounts of mislocalized Fis1 to the ER.

### Mislocalized Fis1-opsin integrates into the ER membrane and is recognized by Spf1 and/or ERAD

We next asked whether mistargeted Fis1 is inserted into the ER membrane. To address this question, we employed N-glycosylation assay since this modification occurs exclusively in the ER lumen and therefore would necessitate the protein to span the ER membrane. To that goal, Fis1 was C-terminally fused with an opsin sequence derived from the N-terminus of bovine rhodopsin, which contains one potential N-glycosylation site and has been shown to lack a targeting role for the tagged protein ^29,30^. Glycosylation of the opsin tag can be used as a readout for the integration of Fis1 into the ER membrane.

Fis1-opsin was first expressed in the *fis1Δ* strain to assess whether the construct is functional and suitable for further experiments. Restoration of the mitochondrial morphology defect caused by deletion of *FIS1* confirmed that the construct is functional (Fig. 2A). The plasmid encoding for Fis1-opsin was then transformed into WT, *djp1Δ*, *spf1Δ*, and *djp1Δ/spf1Δ* strains. Western blot analysis revealed expression of the tagged protein and an additional higher molecular weight band recognized by the anti-opsin antibody in all deletion strains. Of note, the amounts of Fis1-opsin and its modified version were reduced in cells deleted for Djp1 and elevated in strains lacking Spf1 suggesting a stabilization of the protein in the absence of Spf1 (Fig. 2B).

**Figure 2.**
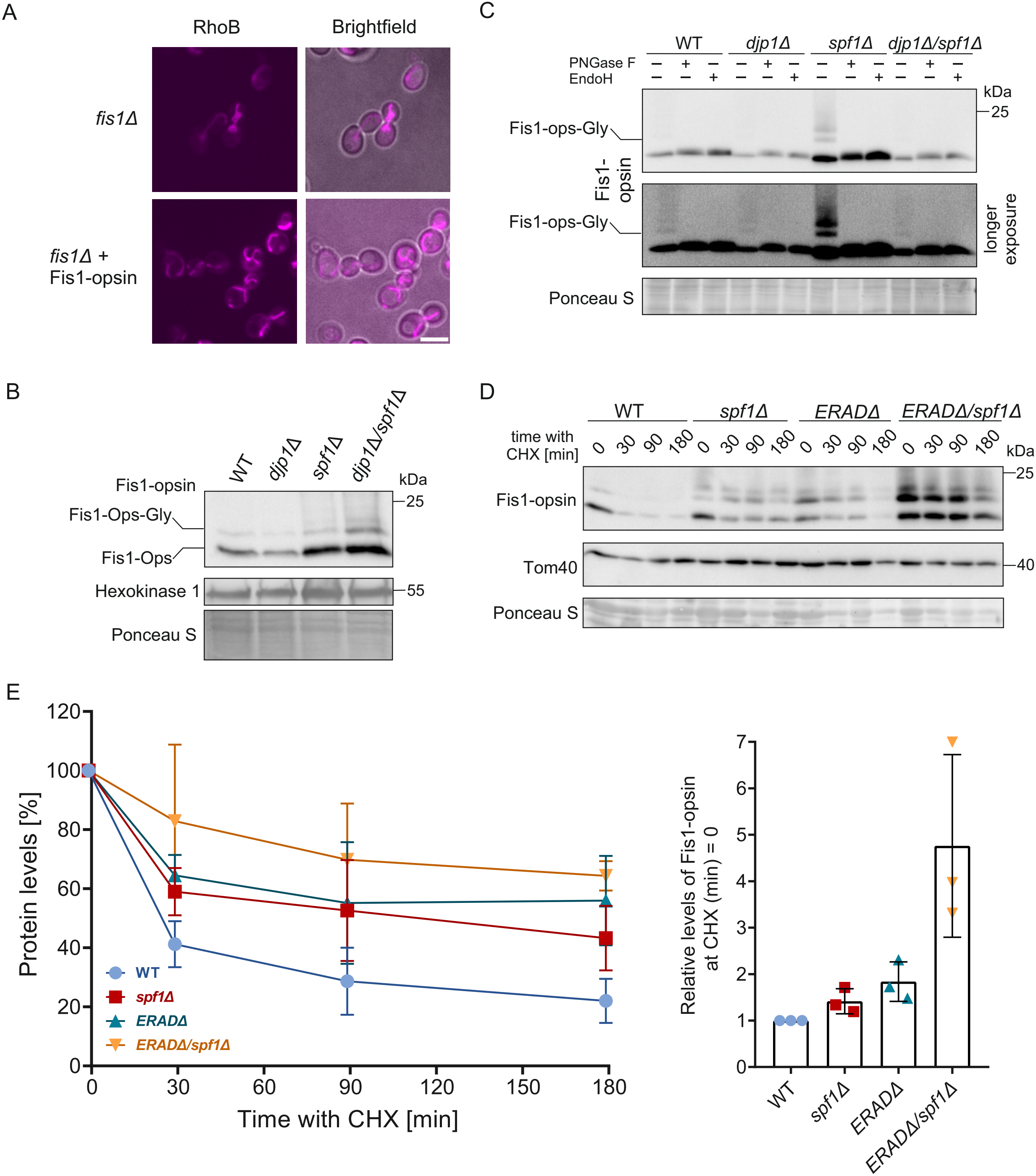
Fis1-opsin is N-glycosylated upon ER mislocalization. **(A)** *fis1Δ* cells were transformed with an empty plasmid or with a plasmid encoding Fis1-opsin. Cells were analyzed by fluorescence microscopy and Rhodamine B (RhoB) was used to stain mitochondria. A representative image is shown. Scale bar, 5 μm. **(B)** Steady-state levels of Fis1-opsin in the indicated strains were analyzed by immunoblotting using antibodies against opsin and hexokinase. Hexokinase and Ponceau S staining served as loading controls. **(C)** Whole-cell lysates from the indicated strains overexpressing Fis1-opsin were left untreated or were treated with either PNGase F or Endo H and analyzed by immunoblotting with an anti-opsin antibody. Both short and long exposure time periods are shown. Ponceau S staining served as a loading control. **(D)** Cycloheximide (CHX)-chase analysis of Fis1-opsin turnover in the indicated cells. One representative experiment out of three independent biological replicates is shown. Proteins were analyzed by immunodecoration with antibodies against either opsin or Tom40, which was used as a loading control. **(E)** Left panel: Quantification of Fis1-opsin signals normalized to the signal for Tom40. For CHX-chase experiments, the normalized signal at 0 min for each strain was set to 100%. Right panel: For steady-state analysis, the normalized Fis1-opsin signal at t=0 in each strain was determined. The value in WT cells was set to 1. Data represent three independent biological replicates.

To test whether the upper bands represent glycosylated species, whole-cell lysates from these strains were analyzed directly or were subjected to treatment with either peptide N-glycosidase F (PNGase F) or endoglycosidase H (Endo H), both of which specifically remove N-linked oligosaccharides from glycoproteins. As shown in Fig. 2C, the upper bands indeed disappear upon treatment with either enzyme confirming glycosylation of Fis1-opsin in all four strains. Of note, the intensity of the glycosylation band in *spf1Δ* cells is the strongest, further supporting the notion that Spf1 is the major quality control factor for Fis1.

Next, we wished to investigate whether ERAD elements contribute to the removal of glycosylated Fis1-opsin. To that goal, the construct was expressed in WT, *spf1Δ*, *ERADΔ*, and *spf1Δ*/*ERADΔ* strains. The ERAD-deficient strain carries deletions of the central ERAD factors *ASI1, DOA10*, and *HRD1* ^31^ and for simplicity is referred to hereafter as the *ERADΔ* strain. Cells were treated with cycloheximide to inhibit protein synthesis and thereby monitor Fis1-opsin turnover over time (Fig. 2D). In WT cells, Fis1-opsin levels decreased progressively during the chase, while in the deletion strains the construct was more stable (Fig. 2D, E). Interestingly, the highest stabilization effect was observed in the *spf1Δ/ERADΔ* strain. The steady-state levels of Fis1-opsin prior to the cycloheximide chase also differed between the strains. Relative to WT, Fis1-opsin levels were detected in moderately higher levels in either *spf1Δ* or *ERADΔ* strains but were the highest in the combined *spf1Δ/ERADΔ* strain. These observations indicate that the combined deletion of *SPF1* and ERAD components increases the abundance and stability of Fis1-opsin, with the strongest effect observed upon mutual deletion of *SPF1* and the ERAD machinery (Fig. 2E, right panel). Together, the results support independent and somewhat overlapping roles for Spf1 and ERAD in the turnover of mislocalized Fis1-opsin.

Overall, these findings demonstrate that Fis1-opsin can acquire an N-glycosylated form, indicating exposure of its C-terminal opsin tag to the ER lumen and integration of its transmembrane segment into the ER membrane. The increased abundance and stability of the tagged protein in *spf1Δ*, *ERADΔ*, and particularly *spf1Δ/ERADΔ* cells further suggest that both Spf1 and ERAD contribute to the clearance of mislocalized or aberrantly inserted Fis1-opsin.

### Loss of Djp1 promotes ER localization of GFP-Mim1

It has previously been reported that overexpression of GFP-Mim1 results in partial mislocalization to the ER ^26^. In that earlier study, GFP-Mim1 was detected in both mitochondrial and ER fractions, indicating that the overexpressed fusion protein can be membrane-associated at both locations. Based on these findings, we sought to investigate, in addition to Fis1, the mistargeting of Mim1 as another OMM protein and to identify factors that influence its subcellular distribution. We first assessed whether the GFP-Mim1 construct was functional. To that aim, the construct was expressed in WT and *mim1Δ* cells, and growth assays were performed to determine whether GFP-Mim1 could complement the growth defect associated with loss of *MIM1*. GFP-Mim1 fully restored the growth phenotype of the *mim1Δ* strain with either glucose or galactose as carbon source and at all tested temperatures, indicating that the fusion protein is functional (Supp. Fig. 1). Of note, expression of GFP-Mim1 did not have any effect on the growth of WT cells (Supp. Fig. 1). Assuring functionality, GFP-Mim1 was transformed into strains deleted for the same ER quality control factors used in figures 1 and 2 and expression in all employed strains was confirmed by immunodetection (Fig. 3A).

**Figure 3.**
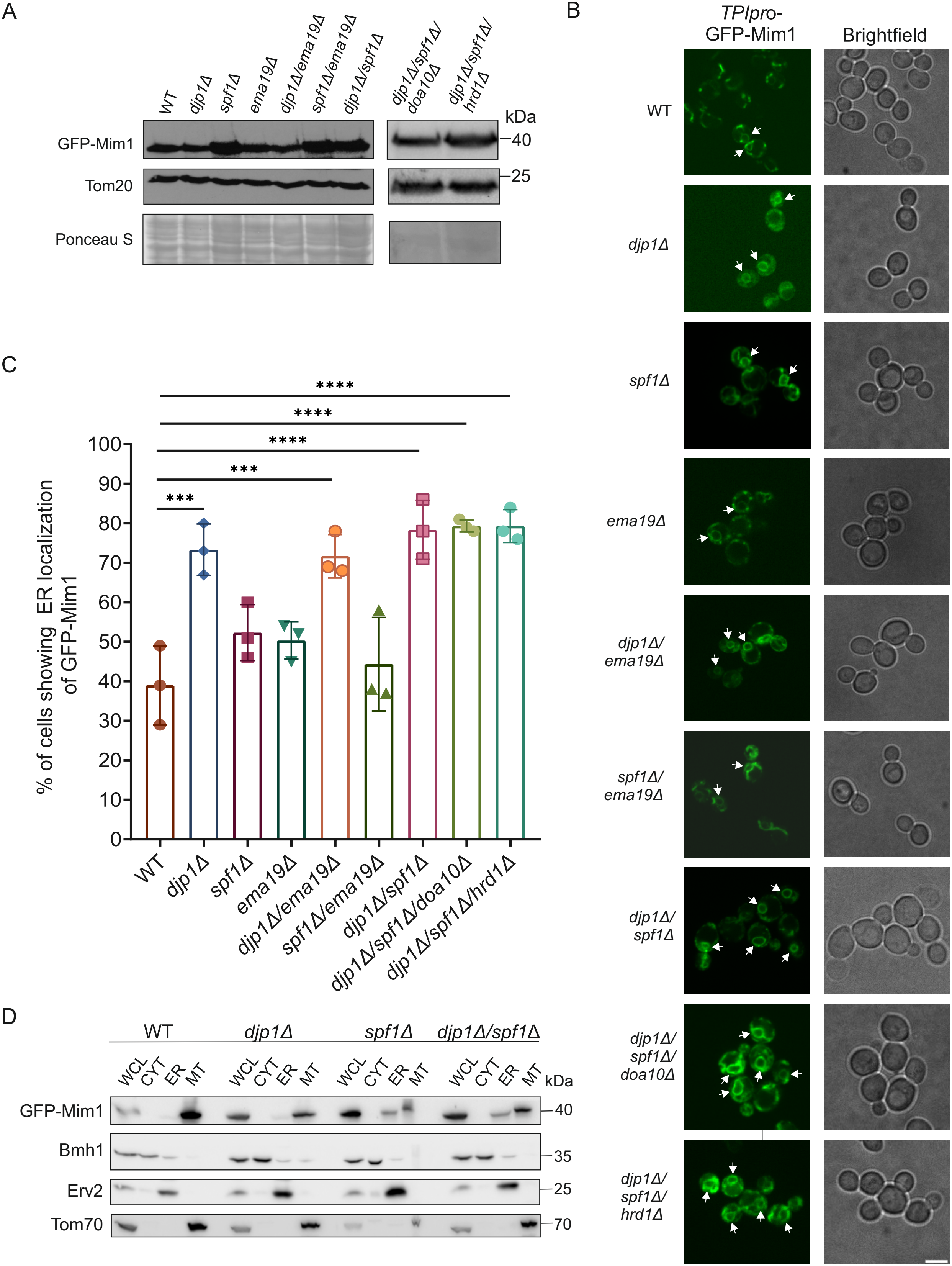
Loss of Djp1 promotes the ER mislocalization of GFP-Mim1. **(A)** Immunoblot analysis of GFP-Mim1 in whole cell extracts of the indicated strains Proteins were separated by SDS-PAGE and immunodetected with antibodies against either GFP or Tom20. Tom20 and Ponceau S staining served as loading controls. **(B)** The indicated cells overexpressing GFP-Mim1 were analyzed by fluorescence microscopy. Representative images are shown. Typical perinuclear ER structures are indicated by arrowheads. Scale bar, 5 μm. **(C)** Quantification of GFP-Mim1 ER mislocalization in the strains shown in (B). One hundred cells were analyzed in each of three independent biological replicates, and the percentage of cells displaying a perinuclear, ER-like GFP-Mim1 pattern was determined. Data show mean ± SD. Statistical significance was determined using one-way ANOVA test with Dunnett’s multiple comparisons test relative to WT; *** *P* ≤ 0.001; **** *P* ≤ 0.0001. **(D)** Subcellular fractionation of cells expressing GFP-Mim1. Whole-cell lysate (WCL), cytosolic (CYT), ER, and mitochondrial (MT) fractions from the indicated strains were analyzed by immunoblotting. GFP-Mim1 was immunodetected with antibodies against GFP. Bmh1, Erv2, and Tom70 served as markers for cytosol, ER, and mitochondria, respectively.

Having confirmed the functionality and expression of GFP-Mim1, we next analyzed its subcellular distribution in the different deletion backgrounds. Detecting the typical peri-nuclear ER staining by fluorescence microscopy revealed that loss of *DJP1* produced the most pronounced increase in ER-associated GFP-Mim1 signal (Fig. 3B). Whereas in WT cells, GFP-Mim1 mistargeting to the ER was observed in 39% of cells, this value increased to 73% in *djp1Δ* cells (Fig. 3B, C). Intermediate frequencies of ER-associated GFP-Mim1 were observed in *spf1Δ* and *ema19Δ* cells. The strongest phenotype was observed in the double deletion *djp1Δ/spf1Δ* strain, in which 78% of cells displayed GFP-Mim1 mistargeting to the ER (Fig. 3B, C). Additional deletion of ERAD components like either *DOA10* or *HRD1* did not further increase this phenotype. It is important to note that in all inspected strains, even those where an ER mislocalization was clearly visible, GFP-Mim1 was also found in substantial amounts in the tubular structures of mitochondria. In summary, the microscopy data indicates that the loss of *DJP1* has the strongest effect on GFP-Mim1 distribution to the ER, while other factors (like Spf1 and ERAD) have only minor contribution, if at all, to such mistargeting.

Next, we wanted to validate the mis-localization of Mim1-GFP to the ER by an independent method and therefore performed sub-cellular fractionation. Whole-cell lysate (WCL), cytosolic (CYT), ER, and mitochondrial (MT) fractions were isolated from the indicated cells and analyzed by immunoblotting. Whereas, in WT cells the vast majority of the GFP-Mim1 signal was detected in the mitochondrial fraction, a clear signal in the ER was observed in the inspected deletion strains (Fig. 3D). As mentioned above, even in the *djp1Δ/spf1Δ* double-deletion strain where more than 75% of the cells exhibited ER staining with GFP-Mim1 (Fig. 3C), most of the protein molecules still appear in the mitochondrial fraction (Fig. 3D).

### ER-mislocalization of overexpressed Mim1 can be rescued by elevated levels of either Mim2 or Djp1

We hypothesize that the GFP-Mim1 mislocalization might be caused by its overexpression. To test this, GFP-Mim1 was expressed under the control of the endogenous *MIM1* promoter, and protein extraction confirmed that the protein was expressed in all tested strains (Fig. 4A). In agreement with previous observations ^18^, the levels of GFP-Mim1 were reduced upon deletion of *DJP1* (Fig. 4A). GFP-Mim1 levels in WT cells were then compared with those obtained using the plasmid-borne *TPI*pr-GFP-Mim1 construct used in Fig. 3. Flow cytometry analysis showed that overexpression under the control of the *TPI* promoter yielded about five-fold higher GFP fluorescence signal than under the *MIM1* promoter (Fig. 4B). Fluorescence microscopy was subsequently used to assess GFP-Mim1 localization when expressed under its endogenous promoter (Fig. 4C). In contrast to the overexpressed construct, GFP-Mim1 expressed at normal levels did not display in any of the inspected strains the distinct perinuclear ring characteristic of ER localization. These findings indicate that elevated GFP-Mim1 expression contributes to its appearance at the ER and suggest that the ER localization observed in the previous experiments is not caused simply by fusing GFP to the protein.

**Figure 4.**
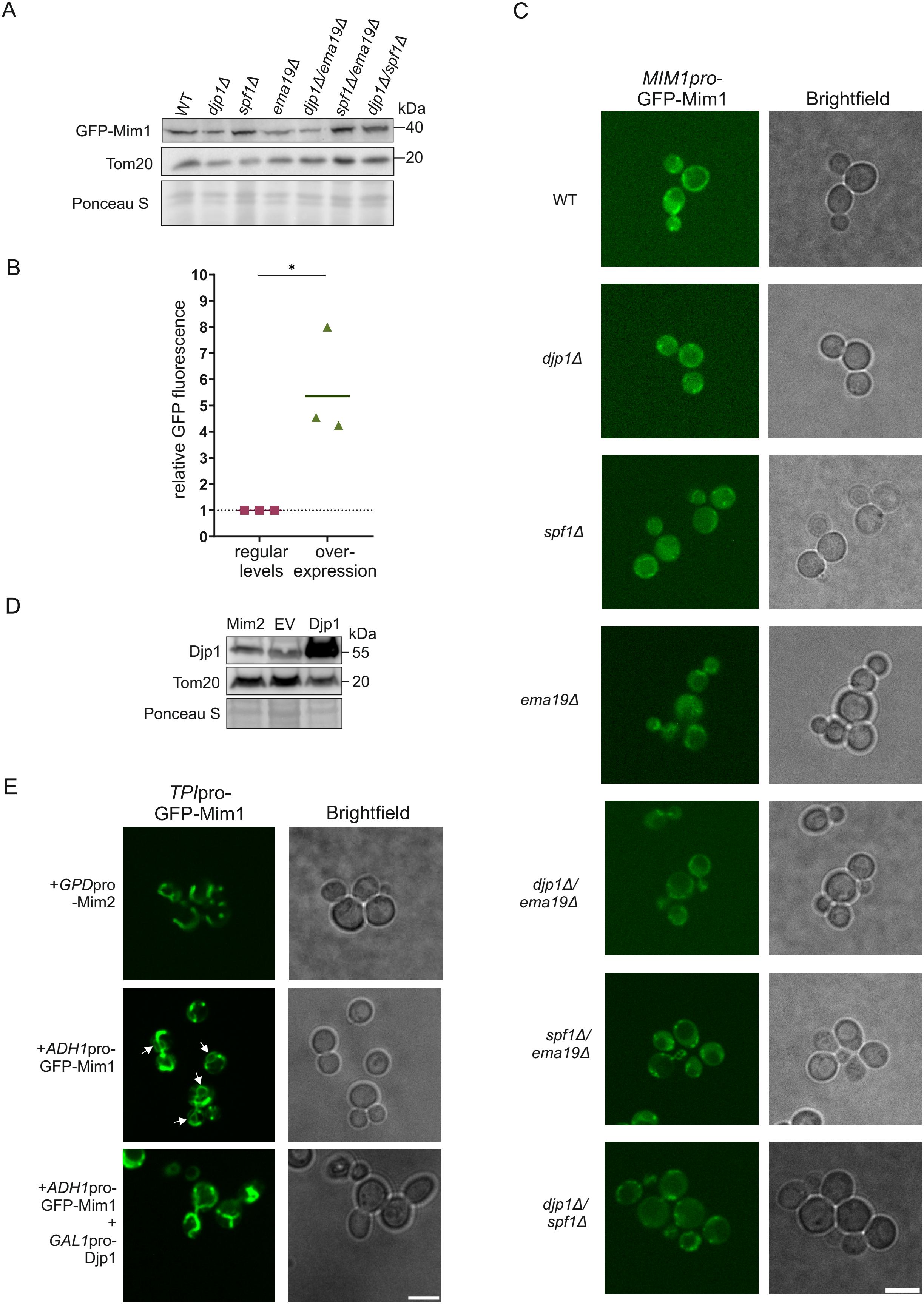
GFP-Mim1 ER mislocalization is caused by elevated expression level and is suppressed by overexpression of either Mim2 or Djp1. **(A)** Immunoblot analysis of GFP-Mim1 expressed in the indicated strains under the control of the regular *MIM1* promoter. Whole-cell lysates of the indicated strains overexpressing GFP-Mim1 were analyzed by SDS-PAGE and immunoblotting using antibodies against GFP and Tom20. Tom20 and Ponceau S staining served as loading controls. (B) GFP fluorescence intensity was measured by flow cytometry in WT cells carrying either *MIM1*pro-Mim1-GFP or *TPI1*pro-Mim1-GFP (100,000 events per sample). For each biological replicate (n=3), the median signal was corrected for autofluorescence and normalized to the signal of *MIM1*pr-Mim1-GFP, which was set to 1. Signs represent individual biological replicates; horizontal lines indicate geometric means. Statistical analysis was performed on log_10_-transformed values using a one-sample t test against 0, p* < 0.05. (C) Fluorescence microscopy of GFP-Mim1 expressed from the endogenous *MIM1* promoter in the indicated strains. Representative images are shown. Scale bar, 5 μm. **(D)** Djp1 is overexpressed in the relevant cells. Whole cells extract of the depicted cells were analyzed by immunodecoration with the indicated antibodies. Mim2, cells with overexpression of *MIM2* from *GPD* promoter; EV, GFP-Mim1 overexpression from genomic *ADH1* and plasmid-borne *TPI1* promoters; Djp1, GFP-Mim1 overexpression with elevated expression of DJP1 by growth in galactose-containing medium. Tom20 and Ponceau S staining served as loading controls. **(E)** Fluorescence microscopy of GFP-Mim1 in strains with enhanced *MIM2* or *DJP1* expression. Upper panels: genomic overexpression of *MIM2* from *GPD* promoter; Middle panels: GFP-Mim1 overexpression from genomic *ADH1* and plasmid-borne *TPI1* promoters; Lower panels: GFP-Mim1 overexpression as in the middle panels with elevated expression of DJP1 by growth in galactose-containing medium. Representative images are shown. Scale bar, 5 μm.

Our conclusion that the mislocalization of GFP-Mim1 is caused by its overexpression suggests that one or more elements in its biogenesis pathway might get saturated by the elevated levels of the protein. To examine this possibility, we overexpressed in parallel to Mim1 either the J-domain protein Djp1, which mediates its import ^18^, or its functional partner Mim2 that forms a tight complex with Mim1 ^25^. First, GFP-Mim1 was examined in a strain in which *MIM2* was genomically overexpressed from the constitutive strong *GPD* promoter. Under these conditions, GFP-Mim1 did not exhibit the perinuclear ring pattern associated with ER localization (Fig. 4E, upper images). This observation suggests that increased Mim2 abundance can reduce the ER mislocalization of GFP-Mim1.

A second strain expressed N-terminally GFP-tagged Mim1 from the genomic *ADH1* promoter. This strain did not show the pronounced ER mislocalization observed with plasmid-borne *TPI*pro-GFP-Mim1 probably because the levels of GFP-Mim1 were not high enough (not shown). To generate the overexpression condition required to observe mislocalization to the ER, this strain was additionally transformed with the previously used plasmid encoding GFP-Mim1 under the control of the TPI promoter. Under these conditions, GFP-Mim1 displayed an ER-associated signal, comparable to that observed previously in Fig. 3 (Fig. 4E, middle images). These results further support the notion that high GFP-Mim1 expression promotes its ER mislocalization. Then, on top of such immense expression of GFP-Mim1, *DJP1* expression was modified to be controlled by the galactose-inducible *GAL1* promoter. When cells were grown in galactose-containing medium to induce very high levels of *DJP1* expression (as verified by immunostaining in Fig. 4D), GFP-Mim1 no longer displayed the characteristic perinuclear ER pattern (Fig. 4E, lower images). This experiment links increased Djp1 expression with reduced ER mislocalization of overexpressed GFP-Mim1.

Collectively, these results indicate that ER mislocalization of GFP-Mim1 is strongly dependent on expression level. Expression from the regular *MIM1* promoter did not result in the pronounced ER pattern observed upon boosted expression. Moreover, increasing the abundance of either Mim2 or Djp1 suppressed the ER-associated GFP-Mim1 pattern under overexpression conditions. These findings suggest that the ER accumulation of GFP-Mim1 reflects saturable processes like precursor stabilization and targeting, membrane insertion, or assembly with an interaction partner, for which Djp1 and Mim2 seem to be limiting factors.

### Mislocalized Mim1 gets integrated into the ER membrane and subsequently glycosylated and mannosylated

Next, we asked whether the mislocalized Mim1 remains peripherally associated with the ER membrane or becomes integrated into it. To address this question, we C-terminally fused the opsin tag to Mim1. Mim1-opsin complemented the growth defect of *mim1Δ* cells under all tested conditions, indicating that the fusion protein is functional (Fig. 5A). Next, we tested whether this Mim1 variant can get glycosylated as readout for integration of Mim1 into the ER membrane with a luminal facing protein segment. For that, we transformed Mim1-opsin into strains deleted for *DJP1*, *SPF1*, or both and analyzed whole cell extracts of these strains. Notably, an upper protein band that might represent glycosylation was detected in the three deletions trains (Fig. 5B). Of note, as for the native Mim1 and other Mim1 variants, the levels of Mim1-opsin were reduced in the absence of Djp1 (Fig. 5B). Next, we isolated ER fractions from the transformed cells and treated them with either PNGase F or Endo H to probe whether the upper band represents a glycosylated form. Indeed, this protein band disappeared in response to PNGase F or EndoH treatment for in genetic backgrounds (Fig. 5C). Hence, these results demonstrate N-glycosylation and therefore luminal exposure of the C-terminal opsin tag in the mutated cells. Together, these results show that a fraction of Mim1-opsin molecules is inserted into the ER membrane.

**Figure 5.**
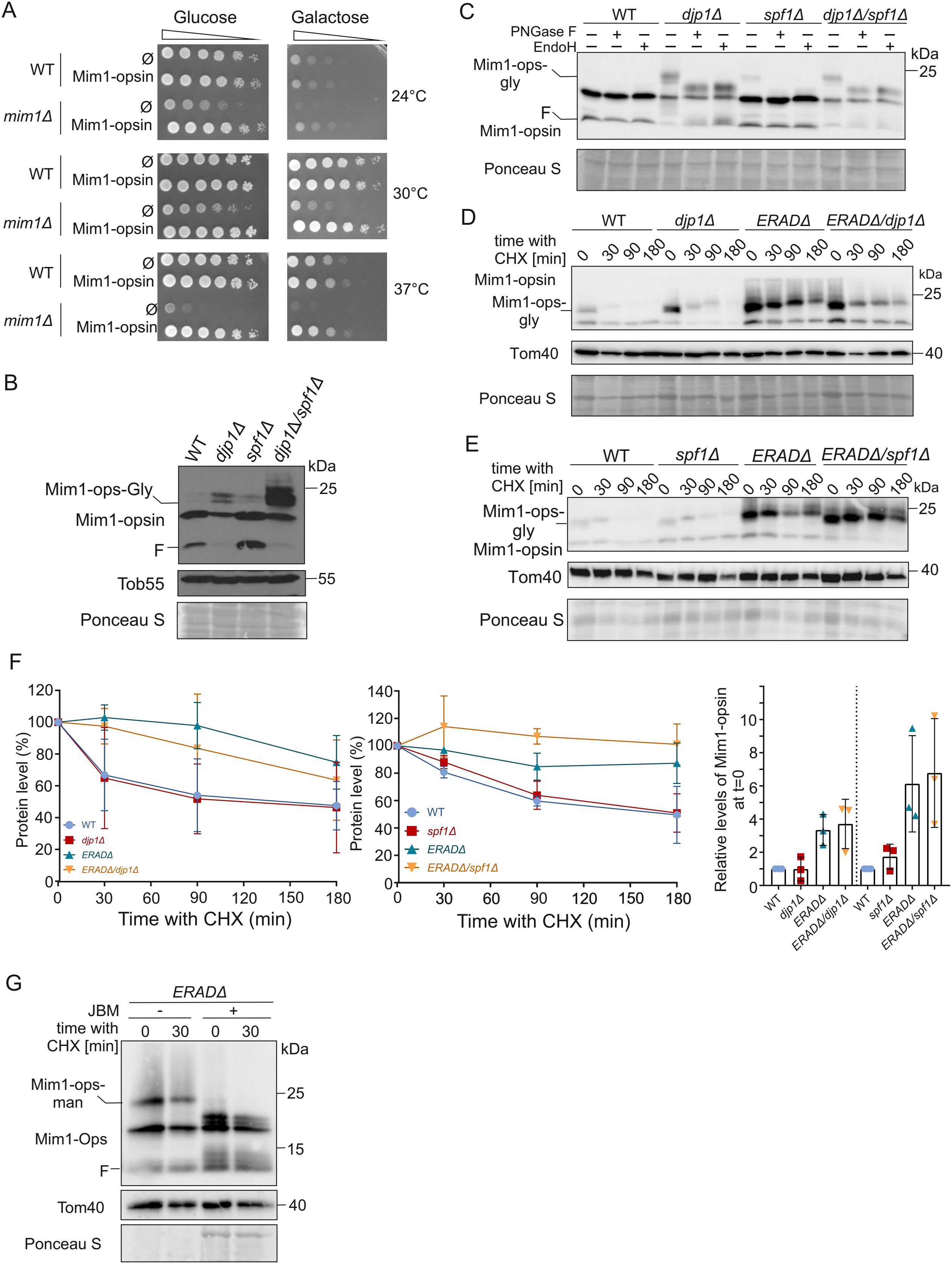
ER-mislocalized Mim1-opsin is N-glycosylated and degraded by ER quality-control pathways. **(A)** Functional complementation of the growth defect of *mim1Δ* cells by Mim1-opsin. The growth of WT and *mim1Δ* cells carrying an empty vector (Ø) or a plasmid encoding Mim1-opsin was analyzed on either glucose- or galactose-containing medium at 24°C, 30°C, or 37°C. **(B)** Immunoblot analysis of whole-cell lysates from the indicated strains was performed with antibodies against either opsin or Tob55. The putative glycosylated species is indicated. F, a faster-migrating Mim1-opsin species probably representing a proteolytic fragment. Tob55 and Ponceau S staining served as loading controls. **(C)** N-glycosylation analysis of Mim1-opsin. ER fractions isolated from the indicated cells expressing Mim1-opsin were left untreated or were treated with either PNGase F or Endo H prior to immunoblot analysis with an α-opsin antibody. Ponceau S staining served as a loading control. **(D, E)** Cycloheximide-chase analysis of Mim1-opsin turnover in the indicated strains. Cells were incubated with cycloheximide for the indicated times. Mim1-opsin was detected by immunoblotting with anti-opsin antibodies; Tom40 and Ponceau S staining served as loading controls. **(F)** Left and middle panels: Quantification of Mim1-opsin signals normalized to Tom40. For cycloheximide-chase experiments, the normalized signal at t=0 min for each strain was set to 100%. Right panel: For steady-state analysis, the normalized Fis1-opsin signal at t=0 in each strain was determined. The value in WT cells was set to 1. Data represent three independent biological replicates. **(G)** Analysis of mannose-dependent modification of Mim1-opsin. *ERADΔ* cells expressing Mim1-opsin were treated with cycloheximide for the indicated times, and protein extracts were incubated in the absence or presence of jack bean mannosidase (JBM) before immunoblot analysis. Tom40 and Ponceau S staining served as loading controls. Modified version of Mim1-opsin and its proteolytic fragment (F) are indicated.

To investigate whether Mim1-opsin is targeted for degradation, we monitored its turnover in the indicated strains by a cycloheximide chase assay. In WT cells, the glycosylated Mim1-opsin species decreased rapidly, whereas a fraction of the non-glycosylated species persisted. Moderately reduced degradation of the glycosylated species was observed upon deletion of *DJP1* and knocking out ERAD components strongly stabilized the glycosylated species, and this stabilization was partially retained in *ERADΔ/djp1Δ* cells (Fig. 5D). In contrast to its effect on Fis1, deletion of *SPF1* enhanced only slightly the stability of Mim1-opsin. Interestingly, combined *ERADΔ/spf1Δ* deletion resulted in a strong stabilization of glycosylated Mim1-opsin (Fig. 5E). Quantification of the amounts of Mim1-opsin confirmed that ERAD deletion had the strongest stabilizing effect, which was further marginally enhanced by loss of *SPF1* (Fig. 5F). These results indicate that ER-exposed Mim1-opsin is subject to ERAD-dependent turnover and that Spf1 contribution to its clearance is only minor.

During the chase, the glycosylated Mim1-opsin species in the *ERADΔ* strain showed a progressive increase in apparent molecular weight. Based on a recent report that ERAD substrates might get mannosylated in the ER lumen ^32^, we wondered whether this change in the apparent migration of Mim1-opsin represents mannose-dependent modification. To test this assumption, lysates from cycloheximide-treated cells were treated with jack bean mannosidase (JBM) ^32^. Notably, JBM treatment eliminated the higher-molecular-weight species (Fig. 5G), indicating that Mim1-opsin indeed undergoes O-mannosylation in addition to N-glycosylation.

Taken together, the GFP-Mim1 fractionation and the Mim1-opsin glycosylation experiments support a model in which a fraction of the Mim1 population is captured at the ER and inserted into the ER membrane. The N-glycosylated and O-mannosylated Mim1-opsin species demonstrate that this ER-associated population exposes its C terminus to the ER lumen and becomes subject to ER-related post-translational modifications and ER-associated quality control. Moreover, the increased stability of Mim1-opsin following disruption of ERAD activity strongly suggest that ERAD is predominantly responsible for Mim1 clearance from the ER.

### Truncation of the C-terminus of Mim1 partially corrects its ER mislocalization

After establishing that Fis1 and Mim1 can be captured at the ER and subjected to ER-associated quality control, we sought to understand the features contributing to the clear differences between the two proteins. For this purpose, the C-terminus (a.a. 79-113) of Mim1 was truncated, rendering a protein of 78 amino acids (Mim1ΔC) resembling a tail-anchored protein like Fis1. Expression of this variant was shown previously to rescue the growth of *mim1Δ* cells suggesting that Mim1ΔC can be functional at the OMM ^33^. The N-terminally GFP-tagged truncated protein was overexpressed in the deletion strains shown in Fig. 6A. Notably, GFP-Mim1ΔC showed reduced steady-state abundance specifically in *djp1Δ* cells, whereas it was not affected in *spf1Δ* or *djp1Δ /spf1Δ* strains. These observations suggest that the dependence of Mim1 on Djp1 is independent of Mim1’s C-terminal domain.

**Figure 6.**
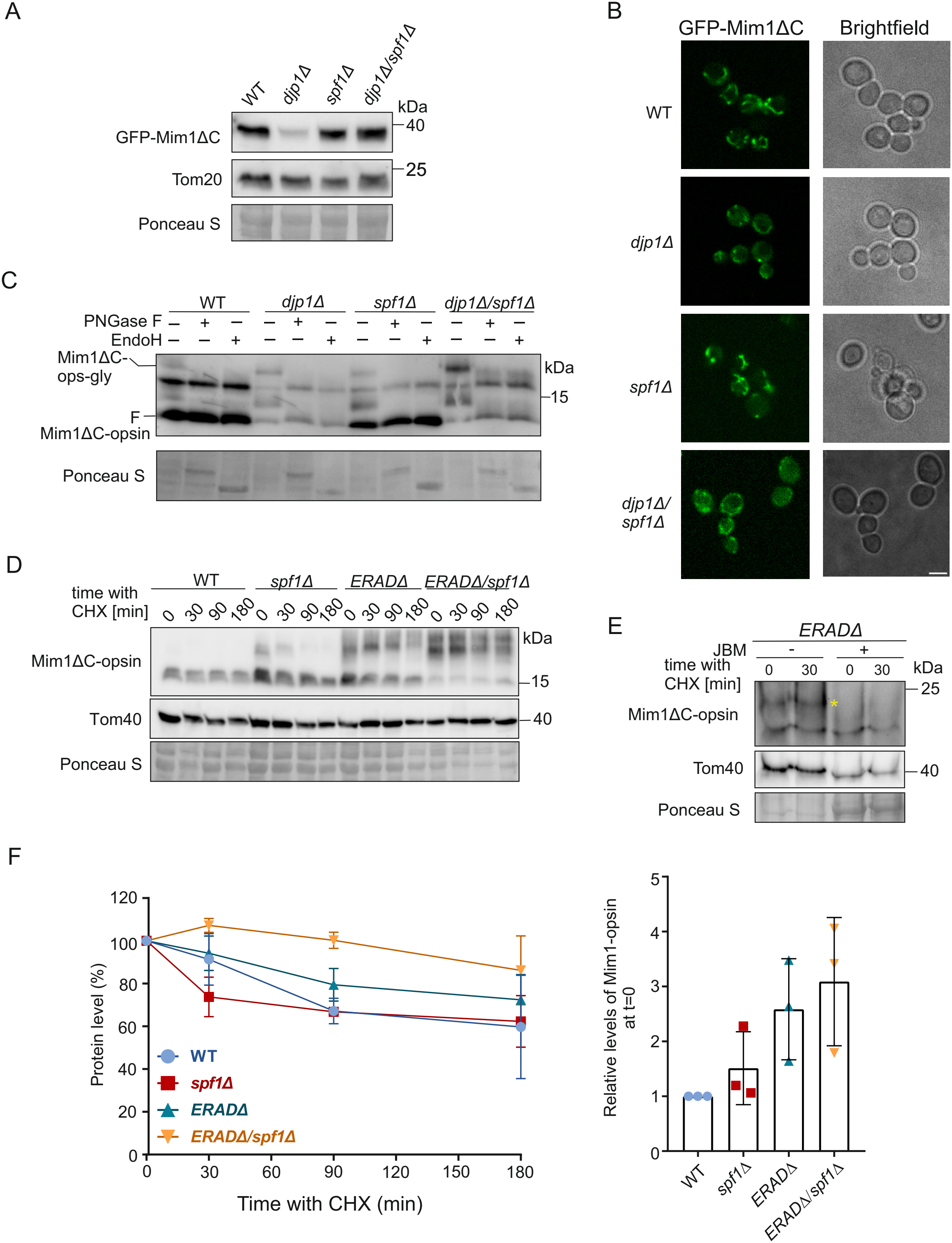
C-terminal truncation of Mim1 reduces the ER mislocalization. **(A)** Immunoblot analysis with anti-GFP antibodies of whole-cell lysates from the depicted strains. Tom20 and ponceau S staining served as a loading control. **(B)** Fluorescence microscopy of GFP-Mim1ΔC in the indicated strains. Representative images are shown. Scale bar, 5 μm. **(C)** N-glycosylation analysis of Mim1ΔC-opsin. WCL fractions from the same cells as in (A) expressing Mim1ΔC-opsin were left untreated or treated with either PNGase F or Endo H prior to immunoblot analysis with an anti-opsin antibody. Ponceau S staining served as a loading control. **(D)** Cycloheximide-chase analysis of Mim1ΔC-opsin turnover. The specified cells were treated with cycloheximide for the indicated times. Mim1ΔC-opsin was detected by immunoblotting; Tom40 and ponceau S staining served as loading controls. **(E)** Analysis of O-mannosylation of Mim1ΔC-opsin. *ERADΔ* cells expressing Mim1ΔC-opsin were treated with cycloheximide for the indicated times, and protein extracts were incubated in the absence or presence of jack bean mannosidase (JBM) before immunoblot analysis. Tom40 and Ponceau S staining served as loading controls. The mannosylated species is indicated by an asterisk. **(F)** Left panel: Quantification of Mim1ΔC-opsin signals normalized to Tom40. For cycloheximide-chase experiments, the normalized signal at 0 min in each strain was set to 100%. Right panel: For steady-state analysis, the normalized Mim1ΔC-opsin signal at t=0 in each strain was determined. The value in WT cells was set to 1. Data represent three independent biological replicates.

Then, we analyzed the localization of the truncated protein by fluorescence microscopy (Fig. 6B). In contrast to full-length GFP-Mim1, which accumulated in the ER (Figure 3B), GFP-Mim1ΔC no longer displayed detectable ER mislocalization in any of the tested strains. Instead, its fluorescence pattern resembled that of a mitochondrial protein (Fig. 6B). Thus, removal of Mim1 C-terminus rescued the ER mislocalization to an undetectable level.

To determine whether Mim1ΔC can still insert into the ER membrane despite its predominant mitochondrial localization, we C-terminally tagged the truncated protein with the opsin tag and performed glycosylation analysis (Fig. 6C). Mim1ΔC-opsin exhibited in all strains a higher-molecular-weight band that was absent after treatment with both glycosidases. This pattern is typical for N-glycosylation, demonstrating that a fraction of the truncated protein is inserted into the ER membrane with its C-terminus exposed to the ER lumen. Notably, whereas in the control cells more of the unmodified protein was detected, the double deletion cells (*djp1Δ/spf1Δ*) showed the highest amount of N-glycosylation of Mim1ΔC-opsin. Therefore, C-terminal truncation does not completely abolish ER insertion of Mim1, even though it strongly reduces ER accumulation of the GFP-tagged protein.

To identify the ER-associated quality control factors responsible for processing Mim1ΔC, we performed a cycloheximide chase assay with the WT, *spf1Δ*, *ERADΔ* and *ERADΔ*/*spf1Δ* strains (Fig. 6D). Comparing the stability of Mim1ΔC in the various strains we noticed that while Mim1ΔC-opsin in *spf1Δ* showed slightly higher steady-state protein levels than the WT, Mim1ΔC-opsin was similarly unstable in this strain as in the control cells (Fig. 6D and F). Deletion of ERAD and even more so the combined deletion of Spf1 with ERAD stabilized the truncated construct. The steady state levels of the protein (time point 0) were the highest in the combined deletion strain (Fig. 6F, right panel).

Since the glycosylated species of Mim1ΔC-opsin in the *ERADΔ* cells displayed a mobility shift similar to that observed for full-length Mim1-opsin (Fig. 6D), we asked whether Mim1ΔC-opsin also undergoes O-mannosylation. ERAD-deficient cells expressing Mim1ΔC-opsin were treated with cycloheximide for 30 minutes, followed by JBM digestion. JBM treatment eliminated the upper migrating protein band, confirming that Mim1ΔC-opsin is O-mannosylated (Fig. 6E). This is consistent with the idea that the ER-inserted fraction of Mim1ΔC follows an ER-associated quality control pathway, as O-mannosylation of ER luminal proteins can promote ERAD^32^.

These results indicate that removal of the Mim1 C-terminus shifts the protein toward a more tail-anchored-like behavior and strongly favors mitochondrial localization. Nevertheless, a sub-population of Mim1ΔC molecules is still inserted into the ER membrane, where it becomes N-glycosylated and O-mannosylated and is targeted mainly by ERAD-dependent quality-control pathways. The reduced abundance of GFP-Mim1ΔC and Mim1-opsin in *djp1Δ* cells further suggests that Djp1 promotes the productive biogenesis and/or stability of the truncated protein, even though it is not required for its gross mitochondrial localization.

### The conserved Djp1 K37 residue is required for normal Mim1 abundance and localization

To further characterize the role of Djp1 in Mim1 targeting, we focused on Djp1 residues potentially involved in the regulation of Mim1. A multiple sequence alignment identified lysine 37 as a conserved residue of particular interest, as it is positioned immediately downstream of the conserved HPD motif (residues 34-36) and has been reported to undergo ubiquitination (Fig. S2A) ^34^. Because ubiquitination at this position could influence activity or protein-protein interactions, K37 was selected for further analysis. For comparison, lysine 158 was also included as it has also been reported to be ubiquitinated, but it is not evolutionarily conserved (Fig. S2A) ^34^. Both residues were independently substituted with alanine using CRISPR-Cas9-mediated point mutagenesis. A schematic representation of these positions within the Djp1 protein is shown in Fig. 7A.

**Figure 7.**
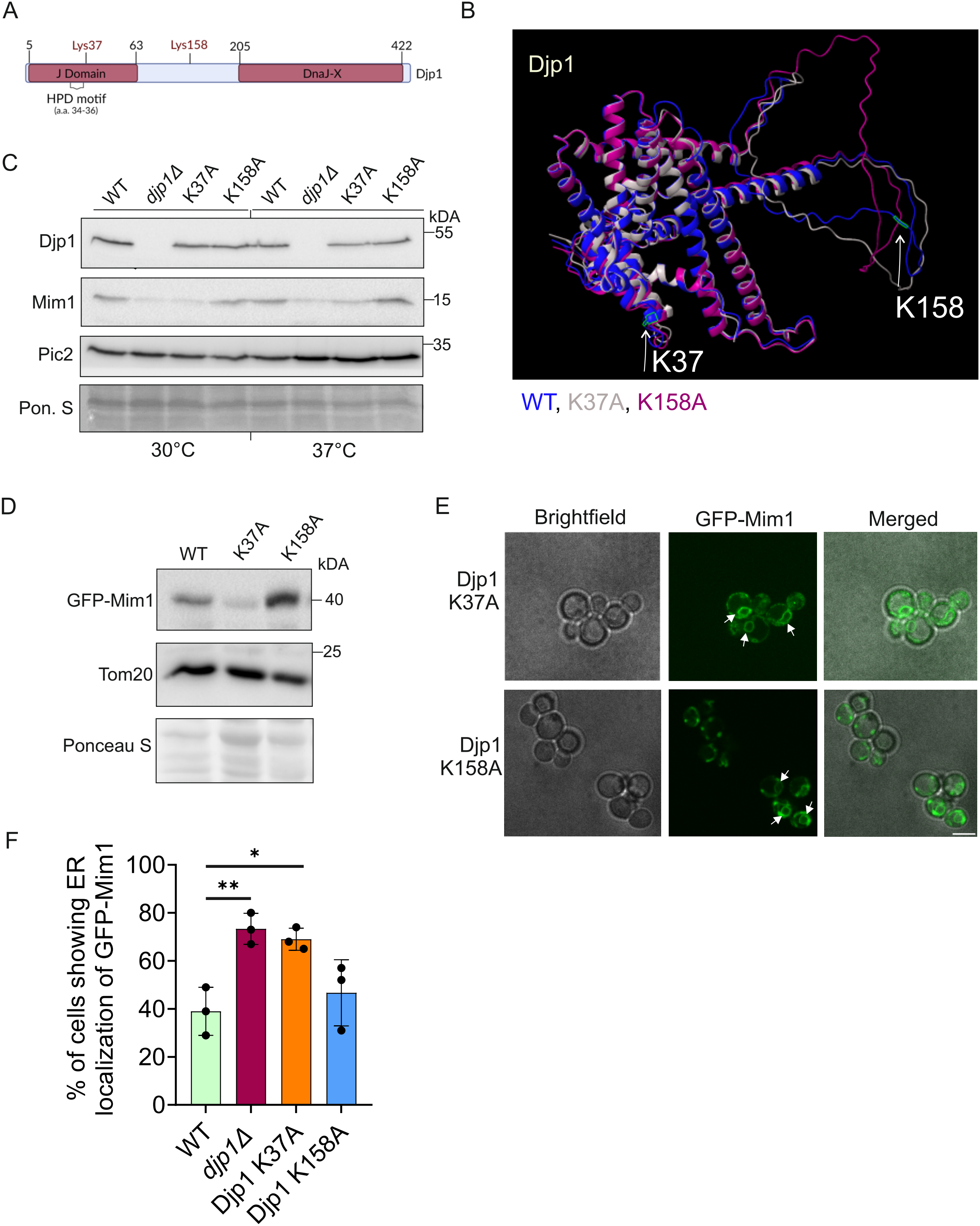
Djp1 Lys37 is required for optimal biogenesis of Mim1. **(A)** Schematic representation of Djp1 domains. The conserved lysine 37 (K37) is located adjacent to the conserved HPD motif, whereas K158 is not conserved. **(B)** Superimposition of AlphaFold models of WT Djp1, Djp1-K37A, and Djp1-K158A, generated using PyMOL. **(C)** WCL were obtained from the indicated strains grown at either 30°C or 37°C. Proteins were analyzed by immunodecoration using antibodies against Djp1, Mim1, and the mitochondrial inner membrane protein Pic2. Pic2 and Ponceau S staining served as loading controls. **(D)** Immunoblot analysis of WCL from WT, *djp1-K37A*, and *djp1-K158A* cells overexpressing GFP-Mim1. Ponceau S staining and Tom20 served as loading controls. **(E)** Representative fluorescence microscopy images of GFP-Mim1 in cells expressing either Djp1-K37A or Djp1-K158A. Typical perinuclear ER structures are indicated by arrowheads. Scale bar, 5 μm. **(F)** Quantification of GFP-Mim1 ER mislocalization in the strains shown in (E). In each of three independent biological replicates, 100 cells were analyzed, and the percentage of cells displaying a perinuclear GFP-Mim1 pattern was determined. The data for WT and *djp1Δ* strains is taken from Fig. 3C. Bars show mean ± SD; dots show individual biological replicates (n=3). Statistical significance relative to WT was assessed by one-way ANOVA with Dunnett’s multiple-comparison test. Adjusted p values: *djp1Δ*, P = 0.0053 (**); *djp1-K37A*, P = 0.0114 (*).

To assess whether the K37A and/or K158A substitutions might affect overall protein structure, AlphaFold models of both mutants were generated and superimposed with the WT protein (Fig. 7B). No major structural differences were observed, suggesting that neither alanine substitution substantially alters the Djp1 fold. However, since ubiquitination cannot currently be modeled by AlphaFold, potential conformational effects of the modification itself cannot be excluded.

To determine whether the mutations affected Djp1 stability, cycloheximide chase assays were performed in the presence and absence of the proteasome inhibitor MG132. Djp1 levels remained stable throughout the chase under all conditions tested, indicating that Djp1 is a stable protein and neither K37A nor K158A mutations caused a detectable stability defect (Fig. S2B). To substantiate these findings, steady-state levels of the various Djp1 variants were then analyzed in cells grown at either 30°C or 37°C (Fig. 7C). WT and mutant versions of Djp1 were expressed at comparable levels at both temperatures. Notably, immunodetection with an anti-Mim1 antibody, a canonical client of Djp1 ^18^, showed that the K37A mutation led to a marked reduction in endogenous Mim1 levels, resembling the decrease observed upon deletion of *DJP1* (Fig. 7C). This finding suggests that lysine 37 may be important for Djp1-dependent Mim1 biogenesis. To test whether this effect also occurred upon overexpression of Mim1, GFP-Mim1 was overexpressed in WT cells and in strains where the Lys37 or Lys158 of Djp1 were mutated (Fig. 7D). GFP-Mim1 levels remained reduced in the K37A mutant relative to both wild-type and K158A strains, indicating that the phenotype is observed also with elevated levels of Mim1.

Next, we tested, by using fluorescence microscopy, whether Djp1 K37A also affected the localization of Mim1 (Fig. 7E). Interestingly, GFP-Mim1 displayed a pronounced perinuclear ring pattern in cells containing the K37A mutant of Djp1, consistent with ER mislocalization. Quantitative analysis confirmed that the extent of GFP-Mim1 mislocalization in the K37A mutant was comparable to that observed in the *djp1Δ* strain (Fig. 7F). In contrast, the K158A mutant displayed GFP-Mim1 localization pattern indistinguishable from wild-type cells. Collectively, these results show that the substitution of the conserved Lys37 of Djp1 impairs Mim1 biogenesis.

### Djp1(K37A) has compromised function

To further characterize the functional consequences of the Djp1 mutations, the wild-type and mutant constructs were overexpressed in WT cells and in a triple deletion strain lacking *DJP1*, *TOM70*, and *TOM71* that shows severe growth retardation ^18^. In addition to the K37A and K158A variants, a third mutant, designated AAA, was generated by replacing the conserved HPD motif with three alanine residues. Protein extraction confirmed comparable expression of all Djp1 variants (Fig. 8A). Notably, an additional higher-molecular-weight Mim1 species was detected in the *djp1Δ*/*tom70Δ/tom71Δ* strain transformed with either an empty plasmid or a plasmid encoding Djp1 HPD to AAA variant (Fig. 8A). To investigate the nature of this species, protein extracts from the triple-deletion strain were left untreated (U), treated with PNGase F (P), JBM, or alkaline phosphatase (AP) before immunoblot analysis (Fig. 8B). PNGaseF and JBM treatment did not influence the upper Mim1 band, arguing against N-glycosylation or O-mannosylation. In contrast, treatment with the alkaline phosphatase eliminated the upper Mim1 band, indicating that the upper protein band represents a phosphorylated version of Mim1. As an internal control for the phosphatase activity, Tom40 displayed a lower molecular weight in the sample treated with alkaline phosphatase than in the other samples. This is consistent with previously reported phosphorylation of Tom40 ^35^. Mim1 was previously reported to be phosphorylated on Ser12 and Ser16 ^36^. Unfortunately, our efforts to identify by mass spectrometry the phosphorylated Mim1 residue(s) in our samples were unsuccessful, maybe because peptides containing Ser12 and Ser16 residues were not detected. The detected phosphorylation of Mim1 in cells with compromised biogenesis of the protein suggests that this modification might be part of quality control measures of mistargeted Mim1.

**Figure 8.**
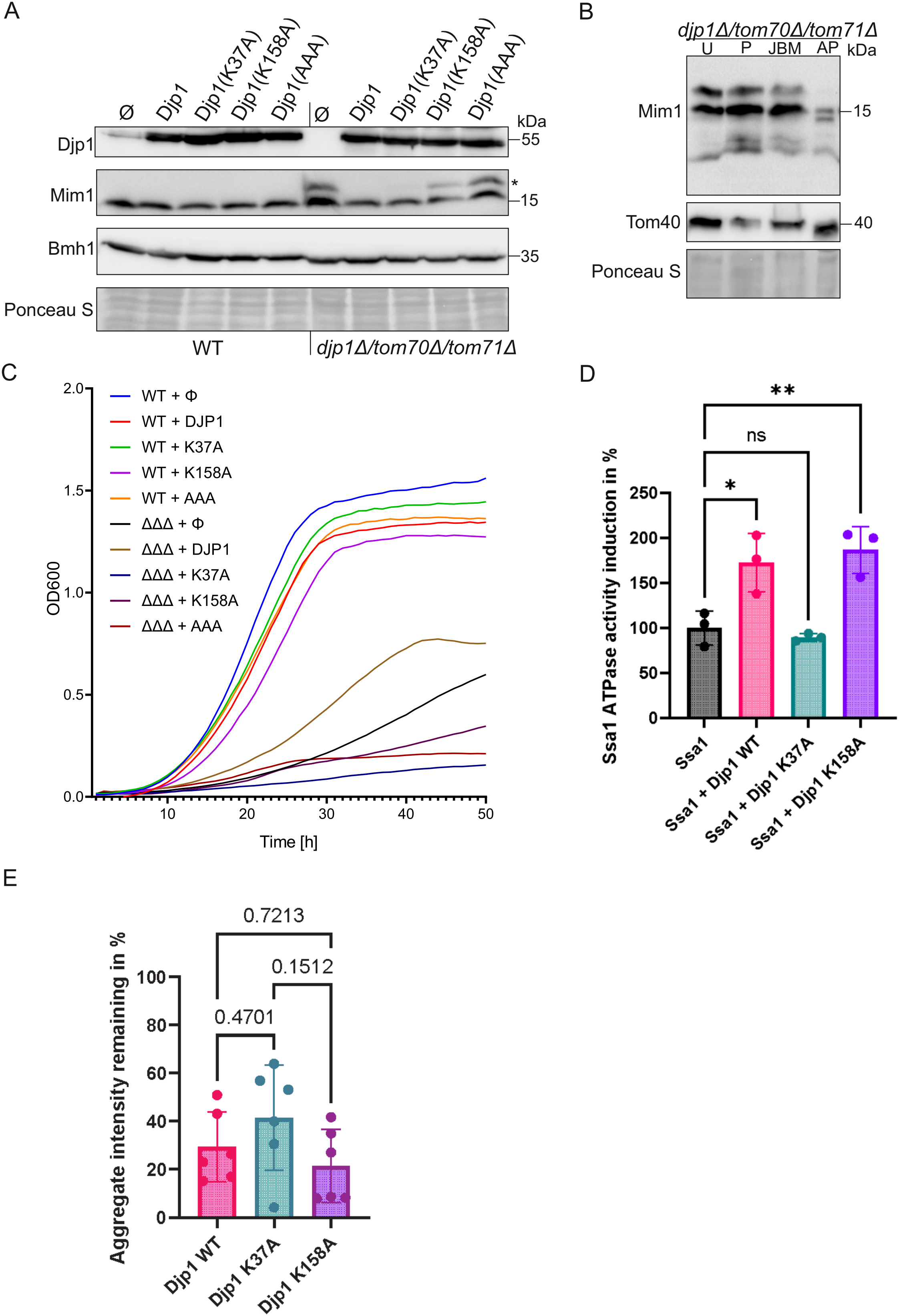
Lys37 of Djp1 is crucial for induction of ATPase activity of Hsp70. **(A)** Whole cell lysates were obtained from either WT or *djp1Δ/tom70Δ/tom71Δ* cells overexpressing the indicated Djp1 variants. Samples were analyzed by immunoblot using the indicated antibodies. A modified version of Mim1 is indicated with an asterisk. Ponceau S staining and Bmh1 served as loading control. **(B)** Whole cell lysate of *djp1Δ/tom70Δ/tom71Δ* cells was treated with the indicated enzymes and analyzed by immunoblotting with the designated antibodies. Tom40 and Ponceau S staining served as loading controls. U, untreated; P, PNGase F; JBM, Jack bean mannosidase; AP, Alkaline Phosphatase. **(C)** Liquid growth assay to monitor the functionality of the indicated Djp1 variants. Growth of cells was monitored by monitoring the OD at 600 nm for 50 h at 37°C in glucose-containing liquid medium. **(D)** ATPase activity of Ssa1 upon stimulation by native Djp1, the K37A variant, or the K158A variant. The ATPase activity of Ssa1 alone was set to 100% and used to normalize the ATPase activity upon induction by the Djp1 variants. Error bars are S.D. of three replicates and statistical significance was tested using ordinary one-way ANOVA The resulting P-values shown above the graph as asterisks (**, P ≤ 0.01; *, P ≤ 0.05; ns, not significant). **(E)** Luciferase was incubated at 45°C to induce aggregation. In the indicated samples Djp1 variants were present and the graph depicts the percentage of remaining luciferase aggregation. The data were normalized to samples without Djp1 (=100 % aggregation). Error bars are S.D. of six replicates and statistical significance was tested using ordinary one-way ANOVA. The resulting P-values shown above the graph.

Since the triple deletion strain exhibits a growth defect, spot assays were performed to assess whether Djp1 itself or any of its mutants could complement this phenotype. To that aim, cells were grown at 24°C, 30°C, or 37°C on either glucose or galactose as carbon source (Fig. S2 C). Only native Djp1 rescued the growth defect of the triple deletion strain, whereas the mutant variants did not restore growth to a comparable extent. A slight rescue capacity was observed for the K158A variant at 30°C on glucose. To confirm these findings, growth was also monitored in liquid culture at 37°C in glucose-containing medium (Fig. 8C). The resulting growth curves were consistent with the spot assay, where only WT Djp1 demonstrated moderate rescue ability while the K158A variant could rescue growth moderately better than the other two mutants.

J-domain proteins (like Djp1) interact with proteins of the Hsp70 family to stimulate their ATP hydrolysis and target protein substrates to Hsp70 for protein folding ^19^. Since the HPD motif of J-domain proteins is essential for the interaction with Hsp70 and Lys37 resides immediately after this motif, we tested the ability of the K37A mutant to induce the ATPase activity of Ssa1, the major cytosolic Hsp70 of *S. cerevisiae*. For that purpose, recombinant WT Djp1 and its mutated variants as well as Ssa1 were used for an ATPase assay (Fig. 8D). Interestingly, whereas WT Djp1 and the K158A variant can clearly induce the ATPase activity of Ssa1, the K37A mutant failed to do so.

Next, we assessed the chaperone activity of Djp1 and its variants to test whether the point mutants interfere with the ability of Djp1 to prevent protein aggregation. To address this question, we incubated firefly luciferase with native Djp1 or its point mutants and monitored the aggregation upon exposure to a heat shock (45°C). All variants were able to suppress the luciferase aggregation (Fig. 8E). Of note, the observed prevention of aggregation activity is independent of the presence of Hsp70 and hence it is not surprising that the K37A mutant did not show a substantially reduced holdase function.

Taken together, these results show that only native Djp1 is completely functionally competent in the triple deletion strain of *DJP1, TOM70* and *TOM71.* The K37A mutant has an impaired ability to induce the ATPase activity of Ssa1, while it can suppress protein aggregation in an ATP- and Ssa1-independent manner. The reduced amounts of Mim1 in the strain containing the Djp1 K37A variant suggest that Hsp70 is required for the involvement of Djp1 in the biogenesis of Mim1.

## Discussion

Efficient targeting of proteins to the OMM is essential for maintaining the organellar proteome and preventing incorrect insertion into other cellular membranes. In this study, we followed the fate of the tail-anchored protein Fis1 and the single-span protein Mim1 upon their mistargeting to the ER. Our findings indicate that a fraction of both proteins can be inserted into the ER membrane, expose their C-terminal region to the ER lumen, become N-glycosylated, and be processed by ERAD. For Mim1, we could show that enhanced levels of either Djp1 or Mim2 counteract the ER accumulation of overexpressed Mim1. Together, these observations support a model in which mitochondrial import capacity and ER-associated quality control jointly determine whether mistargeted OMM proteins are routed correctly to mitochondria or are being mislocalized to the ER and eliminated.

The pronounced ER appearance of mCherry-Fis1 in *spf1Δ* cells is consistent with the established role of Spf1 as a P5A-ATPase that extracts ectopically inserted transmembrane segments from the ER membrane ^15,16^. The N-glycosylation of Fis1-opsin further demonstrates that a portion of mislocalized Fis1 is genuinely integrated into the ER membrane rather than merely peripherally associated with it. Its stabilization in *spf1Δ* and ERAD-deficient cells, which was most pronounced when both pathways were impaired, suggests that Spf1-dependent extraction and ERAD act through independent and somewhat overlapping quality-control routes.

Interestingly, the effects of *DJP1* and *SPF1* deletion were not additive for Fis1. Although mCherry-Fis1 accumulated at the ER in *spf1Δ* cells, no ER mislocalization was observed in *djp1Δ* cells. Unexpectedly, the double deletion contained fewer cells with ER-localized Fis1 than the *spf1Δ* single mutant. One possible explanation is that the two deletions alter membrane properties in opposite or compensatory ways. Spf1 has been implicated in the regulation of ergosterol levels and lipid homeostasis at the ER membrane ^15^, whereas Djp1 has recently been proposed to affect mitochondrial phospholipid metabolism, including pathways that influence mitochondrial membrane composition ^37^. Loss of Djp1 could therefore change the lipid environment of mitochondria, potentially increasing the propensity of Fis1 to insert into or remain at the mitochondrial outer membrane. In the *spf1Δ/djp1Δ* background, such an altered mitochondrial membrane composition might partially counteract the ER-retention phenotype caused by loss of Spf1, thereby reducing the fraction of Fis1 that mislocalizes to the ER. This interpretation provides a plausible link between organellar lipid homeostasis and the differential fates of ER-mistargeted OMM proteins.

Mim1 displayed a different behavior from Fis1. Loss of *DJP1*, rather than *SPF1*, caused the strongest enhancement of the ER localization of GFP-Mim1, whereas Spf1 contributed only marginally to the turnover of Mim1-opsin. In contrast, ERAD had a strong effect on Mim1-opsin stability. The combined deletion of ERAD and Spf1 stabilized Mim1-opsin only slightly further than the absence of ERAD alone, supporting the central role of ERAD in the stability of mistargeted Mim1. The absence of ERAD increased dramatically the portion of the glycosylated form of Mim1 whereas the deletion of Spf1 stabilizes the non-modified form of Mim1. Thus, we propose that Spf1 removes mainly the non-glycosylated proteins whereas ERAD deals with the modified population.

Fis1 appears to be handled mainly by Spf1-dependent extraction from the ER membrane, whereas the fate of Mim1 is dominated by Djp1-dependent biogenesis and ERAD-mediated removal. This distinction is further supported by the known requirement of Djp1 for Mim1 biogenesis. *DJP1Δ* cells have been shown to cause reduced steady-state levels of mitochondrial Mim1, as well as of Mim2 and the MIM complex ^18^. It is important to note that the ER accumulation of GFP-Mim1 was strongly dependent on its expression level. Expression from the native promoter did not produce the perinuclear ER pattern, whereas increased expression of either Mim2 or Djp1 suppressed the mislocalization. This suggests the existence of a saturable step in Mim1 biogenesis for which Mim2 and Djp1 may be limiting. Mim2 could increase the capacity for productive Mim1 insertion and assembly at the OMM. In contrast, Djp1 acts probably in earlier steps by maintaining newly synthesized Mim1 in an import-competent state and supporting productive Mim1 targeting directly from the cytosol to the OMM. Alternatively, Djp1 might also retrieve mistargeted Mim1 molecules from the ER surface, in agreement with the ER-SURF model ^18,21,27^. Obviously, these two options are not mutually exclusive.

The different behaviors of Fis1 and Mim1 led us to ask which characteristics contribute to the distinct destinies. To address this question, we studied a Mim1 variant with truncation of its C-terminus (Mim1ΔC), which renders the protein more similar to a tail-anchored protein like Fis1. This truncation neither prevented ER insertion completely nor abolished its dependency on ERAD. However, it did display mitochondrial localization when tagged N-terminally with GFP. Therefore, the different behaviors of Fis1 and Mim1 can be partially explained by their different C-termini.

Interestingly, we observed that during chase experiments, glycosylated Mim1-opsin and Mim1ΔC-opsin obtained O-mannosylation. This modification was recently reported for a selected number of ERAD substrates in the ER lumen ^32^. Importantly, O-mannosylation does not require the presence of a N-glycan, as it was identified as a parallel quality-control mechanism ^32^. Thus, the opsin tag should not be a prerequisite for O-mannosylation of Mim1. Rather, serine or threonine residues within Mim1 may serve as direct sites for O-mannosylation once the protein has been inserted in the ER membrane. The O-mannosylation of Mim1 demonstrates that this quality control pathway can be taken by substrates that are not necessarily *bona fide* ER resident proteins.

The contribution of Djp1 to the biogenesis of Mim1 raises the question how this J-domain protein could exert this role. A conserved lysine at position 37 of Djp1 was found to be required for normal Mim1 abundance and localization. The K37A mutation reduced both endogenous and overexpressed Mim1 protein levels and caused an accumulation at the ER as observed in *djp1Δ* cells. In contrast, a replacement variant of Lys158A, which is not conserved, behaved like wild-type Djp1. As the K37A substitution did not affect Djp1 levels or stability, and AlphaFold predicted no major structural perturbation, the phenotype likely results from a reduced function as co-chaperone for Hsp70. Together with the inability of the HPD-to-AAA variant to rescue *djp1Δ/tom70Δ/tom71Δ* cells, these findings indicate that both canonical HPD motif and K37 contribute to Djp1 function in the regulation of Mim1. K37 lies directly adjacent to the HPD motif and may therefore influence Hsp70 stimulation. However, because K37 has also been reported as a ubiquitination site, and alanine substitution removes both the side chain and the potential modification, our data cannot distinguish yet between a direct role for K37 likely through its role to activate Hsp70 and a requirement for its ubiquitination.

Overall, we propose that the ER serves a dual role for mistargeted OMM proteins: it acts as a temporary capture surface from which proteins can be retrieved, but also as a quality-control compartment in which inappropriately inserted proteins are recognized and eliminated. It seems that Spf1 and ERAD has each a unique profile of substrates but, under certain conditions, both dislocases can have also redundant functions.

## Acknowledgments

We thank E. Kracker for technical assistance, P. Carvalho for the ERAD deletion strain, and S. Colombo for the anti-opsin antibody. This work was supported by the Deutsche Forschungsgemeinschaft (RA1028/11-1 and SPP 2453-RA1028/14-1 to D.R.; Research Training Group 2364/2 to A.T.S. and D.R., and SPP 2453-KI1988/9-1 to J.K.).

## Author contributions

Conceptualization, A.T.S., G.B., J.K., and D.R.; methodology, A.T.S., G.B., J.D., J.K., and D.R.; investigation, A.T.S., G.B., and J.D.; visualization, A.T.S., G.B., and J.D.; funding acquisition, J.K., and D.R.; project administration, D.R.; supervision, J.K., and D.R.; writing – original draft, A.T.S., and D.R.; writing – review & editing, A.T.S., G.B., J.K., and D.R.

## Materials and Methods

### Yeast strains and growth conditions

Standard practices for manipulation and propagation of yeast cultures were employed throughout this study. Yeast cells were cultivated in nutrient rich medium YP (2% [w/v] bacto peptone, 1% [w/v] yeast extract) or synthetic medium S (0.67% [w/v] bacto-yeast nitrogen base without amino acids) with either glucose (D, 2% w/v), galactose (Gal, 2% w/v,) or glycerol (G, 2% w/v) as carbon source. Transformation of yeast cells was performed with the lithium acetate method. The deletion of the ORFs *DJP1*, *SPF1, EMA19, PDR5, DOA10* or *HRD1* was done via homologous recombination with the KanMX4, NatNT2, HISMX3 or HYGB cassettes. The deletions were confirmed by PCR. Table S1 includes a list of strains used in this study.

### Recombinant DNA techniques

The construct pYX142-Mim1-opsin was created by sub-cloning the *MIM1* ORF from pRS426-TPI-Mim1-GFP into the pYX142 vector utilizing the restriction enzymes *EcoRI* and *BamHI*^26^. To add the C-terminal opsin tag, two complementary primers encoding the opsin sequence and containing *BamHI* and *XhoI* recognition sequences as overhangs were annealed and ligated into the pYX142-Mim1 vector.

To obtain pYX142-Fis1-opsin, the ORF of *FIS1* was digested with *EcoRI* and *BamHI* from pYX142-Fis1-Mim1c and ligated into pYX142. The final Fis1-opsin construct was assembled following the same strategy as described above.

Point mutations in the genomic *DJP1* ORF were introduced by CRISPR-Cas9 with the plasmid P2061 (Addgene plasmid #186299). To obtain *DJP1*-encoding plasmids, the wild-type ORF and the point mutants *DJP1* K37A and *DJP1* K158A were amplified with *EcoRI* and *SalI* flanking sites for insertion into the vector pYX142. The DNA encoding Djp1-AAA variant was synthesized by Eurofins Genomics with flanking *EcoRI* and *SalI* sites and ligated into pYX142 following restriction digest.

The pRS316-*MIM1pr*-GFP-Mim1 construct was assembled in two steps. First, the *MIM1* promoter was isolated from pRS315-Mim1S.c. via *XbaI* and *BamHI* digestion and ligated into pRS316 ^33^. Second, the GFP-Mim1 fragment was subcloned from pYX142-GFP-Mim1 into pRS316-*MIM1pr* using *EcoRI* and *HindIII* sites ^26^.

The pYX142-Mim1ΔC-opsin construct was made by amplifying the MIM1ΔC insert via PCR and using *EcoRI* with *BamHI*. The pYX142-Mim1-opsin plasmid containing the full-length protein was digested with the appropriate enzymes and ligated with the insert. pYX142-GFP-Mim1ΔC was cloned by amplifying MIM1ΔC with primers adding 25-bp vector homology to the insert. The pYX142-GFP vector was linearized with *BamHI* and *HindIII* and all elements were assembled using the NEBuilder HiFi DNA Assembly Master Mix (NEB).

For the expression of recombinant Djp1 variants in *E. coli*, sequences encoding the relevant variants were transferred to the bacterial expression vector pCA528 using Gibson cloning with 22 base pair overhangs, split to either end of each fragment.

A list of all primers and plasmids used in this study can be found in Tables S2 and S3, respectively.

### Growth assays

Yeast cultures were grown in selective liquid media to logarithmic phase and harvested by centrifugation to an OD_600_ of 1. For the drop dilution assay, cell suspensions were resuspended in water and subjected to fivefold serial dilutions. From each suspension, 5 μl aliquots were spotted on selective agar plates and incubated at 24°C, 30°C or 37°C for several days. For the liquid growth assays, the yeast cells were diluted to an OD_600_ of 0.1, and triplicates of each strain were pipetted into a 96-well Microtest plate. Using the SPECTROstar Nano plate reader, the OD_600_ of the strains was measured every 30 min for up to 50 hr. The growth curves were analyzed using the SPECTROstar Nano MARS software.

### Subcellular fractionation

Yeast cultures (2 L) were grown to logarithmic phase in glycerol-containing selective media. The cells were harvested by centrifugation (3,000×g, 5 min, RT) and resuspended in DTT buffer (100 mM Tris, 10 mM DTT) for 10 min at 30°C. Following a wash in spheroplasting buffer (1.2 M sorbitol, 20 mM potassium phosphate, pH 7.2), the cell wall was enzymatically digested using Zymolyase (6 mg/g of cells weight) for 1 h at 30°C. All subsequent steps were performed on ice. The resulting spheroplasts were harvested by centrifugation (2,000xg, 5 min, 2 °C) and resuspended in homogenization buffer (0.6 M sorbitol, 10 mM Tris, pH 7.4, 1 mM EDTA, 0.2% BSA, and 2 mM phenylmethylsulfonyl fluoride (PMSF)).

The cells were then disrupted using a Dounce homogenizer and the resulting suspension represents the whole cell lysate. To remove unbroken cells, nuclei, and large debris, the lysate was subjected to two clarifying spins (2,000xg, 5 min, 2 °C). The clarified supernatant was centrifuged (18,000xg, 15 min, 2 °C) and the supernatant, defined as the post-mitochondrial supernatant (PMS) contained the cytosol and the ER, while the crude mitochondrial fraction was in the pellet. The pellet was collected and washed twice (2,000xg, 5 min, 2 °C) with SEM buffer (250 mM sucrose, 1 mM EDTA, 10 mM MOPS, pH 7.2) containing 2 mM PMSF. The crude mitochondria were subjected to a further centrifugation step (18,000xg, 15 min, 2 °C). To obtain a fraction of purified mitochondria, the crude mitochondrial pellet was layered onto a continuous Percoll gradient and centrifuged (80,000xg, 45 min, 2 °C). Highly pure mitochondria were recovered from the brownish layer at the middle of the gradient, washed five times in SEM buffer, and finally pelleted (18,000xg, 15 min, 2°C).

The PMS was used to isolate ER and cytosolic fractions. To that aim, it was subjected to ultracentrifugation (200,000xg, 1 h, 2°C) and the resulting supernatant represents the cytosolic fraction. The brownish pellet from the ultracentrifugation step was resuspended in 2 mL of SEM buffer (+ 2 mM PMSF) and homogenized via Dounce homogenization (10 strokes). A final clearing spin (18,000xg, 20 min, 2°C) was performed and the resulting supernatant contained the microsomal (ER) fraction.

### Protein analysis by Western blotting

Protein samples for immunoblotting were separated on 12.5% SDS–PAGE gels and subsequently transferred onto nitrocellulose membranes using semi-dry blotting. Membranes were first blocked with 5% skim milk solution, then incubated with specific primary antibodies, and finally immunostained for detection with horseradish peroxidase–conjugated goat anti-rabbit, anti-rat, or anti-mouse secondary antibodies. A list of all antibodies used in this study can be found in Table S4. Band intensities were quantified using ImageJ software.

### Rapid protein extraction

To obtain whole cell extracts, cells were grown to mid-logarithmic phase and harvested at an OD_600_ of 2. The cell pellets were resuspended in 200 µL of NaOH (100 mM) and incubated for 5 min at RT. After centrifugation (3000x*g*, 5 min, RT), the cells were resuspended in 2x sample buffer and heated for 5 min at 95°C. The samples were centrifuged (3000x*g*, 5 min, RT) and the supernatant was analyzed using SDS-PAGE followed by immunoblotting.

### Glycosylation Assay

To assess the N-glycosylation of proteins, the ER fraction or whole cell lysate were reisolated at the beginning of the procedure by ultracentrifugation (186,000xg, 1 h, 2 °C) or centrifugation (13,000xg, 10 min, 2 °C), respectively, and the resulting pellet was resuspended in 20 µL of glycoprotein denaturing buffer (0.5% SDS, 40 mM DTT) and incubated at 95°C for 10 min. Following denaturation, samples were treated at 37°C for 3 hrs with 500 units of either endoglycosidase H (Endo H) or peptide N-glycosidase F (PNGase F) (New England Biolabs) in reaction buffers according to the manufacturer’s instructions. The pellet was resuspended in 20 µL of 2x sample buffer, heated for 10 minutes at 95°C, and analyzed by SDS–PAGE and immunoblotting.

### Protein stability assay

Yeast cultures were grown to mid-logarithmic phase before sampling. For each time point, cells corresponding to an OD_600_ of 2 were harvested and resuspended in 1 mL of fresh media. Cycloheximide (CHX) was added at time zero to a final concentration of 0.1 mg/mL, followed by incubation at 30 °C for the specified durations. Some samples were initially incubated with MG132 (final conc. of 60 μM) at 30°C before the CHX treatment. The cells were collected by centrifugation (3000xg, 5 min, RT), and proteins were isolated using the alkaline lysis method (see above). The lysates were then mixed with 2x sample buffer and heated at 95°C for 5 min. Protein extracts were subsequently separated by SDS–PAGE and analyzed by immunoblotting.

### Mannosylation Assay

To assess protein O-mannosylation, cells were treated with cycloheximide (CHX) as described above and harvested at the indicated time points. WCLs were prepared by zymolyase treatment, and Dounce homogenization. The lysates were centrifuged (13,000xg, 10 min, 2 °C) and resuspended in 100 mM sodium acetate buffer (pH 4.5) containing 2 mM zinc acetate and 2 mM PMSF. SDS was added to a final concentration of 0.5%, and the samples were incubated at 95°C for 10 min. Following denaturation, NP-40 was added to a final concentration of 1%, and each sample was divided into two equal aliquots. One aliquot was treated with jack bean α-mannosidase from *Canavalia ensiformis* (#M7257, Sigma-Aldrich) by adding 5 µL of a 3 M ammonium sulfate solution containing the enzyme, whereas the control aliquot received 5 µL of 3 M ammonium sulfate alone. Samples were incubated at 37°C for 4 hrs with shaking at 500 rpm. Reactions were terminated by adding sample buffer containing 2% SDS, followed by incubation at 65°C for 20 min. Samples were subsequently analyzed by SDS–PAGE and immunoblotting.

### Dephosphorylation of Proteins

To assess possible phosphorylation status of proteins of interest, yeast cells were grown to logarithmic phase and converted to spheroplasts by zymolyase treatment. The cells were disrupted by Dounce homogenization as described above. The whole cell lysate fraction was re-isolated via centrifugation (13,000xg, 10 min, 2 °C). The resulting pellet was resuspended in 1X Thermo Scientific ^TM^ FastAP ^TM^ reaction buffer, followed by addition of 10 U of FastAP Thermosensitive Alkaline Phosphatase and incubation of 1 hr at 37°C. The samples were subsequently heated at 95°C for 5 minutes and analyzed by SDS-PAGE and immunoblotting.

### Fluorescence Microscopy

Cells were imaged using a Zeiss Axio Examiner Z1 spinning disk microscope equipped with a CSU-X1 real-time confocal system and a SPOT Flex CCD camera (both Visitron Systems). Samples were visualized with a Zeiss Plan-Apochromat 63x/1.4 Oil DIC M27 objective. Images were acquired in brightfield, GFP, or RFP channels using AxioVision software (Carl Zeiss). Subsequent image processing, including cropping and channel merging, was performed with Fiji software.

### Flow cytometry

Yeast strains grown overnight at 30°C in glucose containing media were harvested at mid-logarithmic phase and then washed and resuspended in H_2_O before analysis. The samples were analyzed on a CytoFLEX S flow cytometer (Beckman Coulter) using CytExpert software and 100,000 events were recorded per sample. GFP fluorescence was detected in the FITC channel (FL1) with the 488 nm laser. To correct for autofluorescence, the median signal of the WT empty-vector control was subtracted from the median signal of each reporter strain. The corrected values were then normalized to expression under the control of the *MIM1*pr, which was set to 1 for each replicate.

### Protein purification

Recombinant His-tagged Djp1 and the mutant variants Djp1K37A and Djp1K158A were expressed in *E. coli* salt-inducible BL21 (DE3) in LB medium. The cultures were grown at 37°C with shaking until an OD_600_ of 0.5 – 0.7, the expression was then induced with 1 mM IPTG and shifted to 20°C for expression overnight. The cells were harvested by centrifuging at 6000 rpm for 30 min and the cell pellet was resuspended in lysis buffer (50 mM HEPES pH 8, 750 mM KCl, 10% v/v glycerol, 5 mM β-mercaptoethanol (β-ME), 1 mM PMSF, 1 tablet/50 mL c0mplete protease inhibitor, DNase I), and the cells were lysed by sonication for 10 min at 70% power (10 sec active, 20 sec pause). The lysate was cleared by ultracentrifugation at 16000 rpm for 40 min and the cleared lysate was incubated with 1 ml of buffer equilibrated Ni-NTA agarose beads per l ml of main culture on a roller for 1 h at 4 °C. The beads were washed with 10 column volumes (CV) of lysis buffer and 2 CV of wash buffer (50 mM HEPES pH 8, 500 mM KCl, 10% v/v glycerol, 50 mM imidazole, 5 mM β-ME) before eluting in fractions of 1 ml with the elution buffer (wash buffer with 500 mM imidazole). The most concentrated fractions were pooled and dialyzed in a 12 kDa MW cut-off dialysis membrane in 2 l of dialysis buffer (50 mM HEPES pH 8, 100 mM KCl, 10% v/v glycerol, 1 mM DTT) overnight at 4 °C. His6-Ulp1 was added to the pooled protein before dialysis to cleave the His-tag. A reverse Ni-NTA affinity purification was performed next, to remove non-cleaved His-Sumo-Djp1 as well as the Ulp1 protease and nonspecifically binding proteins. The flow through was collected, aliquoted, flash frozen in liquid nitrogen and stored at -80°C. His-SUMO-tagged Ssa1 was expressed at 20°C overnight after induction with 1 mM IPTG. The purification protocol was the same as above with the following modifications. The bacteria were lysed in lysis buffer LWB150 (40 mM HEPES pH 7.4, 150 mM KCl, 5 mM MgCl_2_, 5 % glycerol (w/v), 10 mM β-ME) with Dnase1 and 1 mM PMSF, 1 tablet/50 mL c0mplete protease inhibitor. The Ni-NTA agarose beads were washed with 50 to 100 CV of LWB150, followed by 10 CV of LWB150 supplemented with 1 mM ATP. Ssa1 was eluted with LWB150 buffer containing 250 mM imidazole.

### ATPase assay

The assay was adapted from previous protocols ^38^. Protein samples were prepared in duplicates of 50 μl containing 6 μM Ssa1 and 1.6 μM of the respective J-domain protein in reaction buffer (50 mM HEPES pH 7.4, 100 mM KCl, 5 mM MgCl_2_, 0.02% Triton X-100). One of the duplicates was subjected to 85°C for 15 min as control for ATPase activity independent free phosphate and allowed to cool back to RT. ATP was added to a final concentration of 1 mM to start the ATPase reaction. After 1 h at RT, 160 μl of green malachite reaction solution (2:1:3 dilution of 0.082% (w/v) green malachite, 5.7% (w/v) ammonium heptamolybdate tetrahydrate (in 6 M HCl) and water) and 20 μl of 34% (w/v) sodium citrate dihydrate was added. Absorbance of the phosphate-complex was measured at 650 nm in a plate reader (Infinite F200 PRO, Tecan) to measure the final concentration of free phosphate produced in the ATPase reaction. Phosphate concentrations of heat-shock samples were subtracted and resulting values were normalized to the sample containing Ssa1 and no JDPs as 100%.

### Aggregation Suppression assay

Samples with 0.3 µM firefly luciferase were incubated with 5 µM of the respective chaperone in AP buffer (50 mM Tris pH 7.4, 150 mM KCl, 10 mM MgCl_2_, 2 mM DTT) on ice. Aggregation was induced by transferring the sample to a preheated (45°C) cuvette. Size analysis was done 4 min after the heat shock using Viscotek 802 dynamic light scattering instrument. Two peaks were observed with a hydrodynamic radius of around 70-250 nm for oligomers, and one larger than 1000 nm for aggregates. The intensity of the aggregate portion in the overall size distribution was quantified using the OmniSIZE 3.0 software.

---

**Supp Fig. 1.**
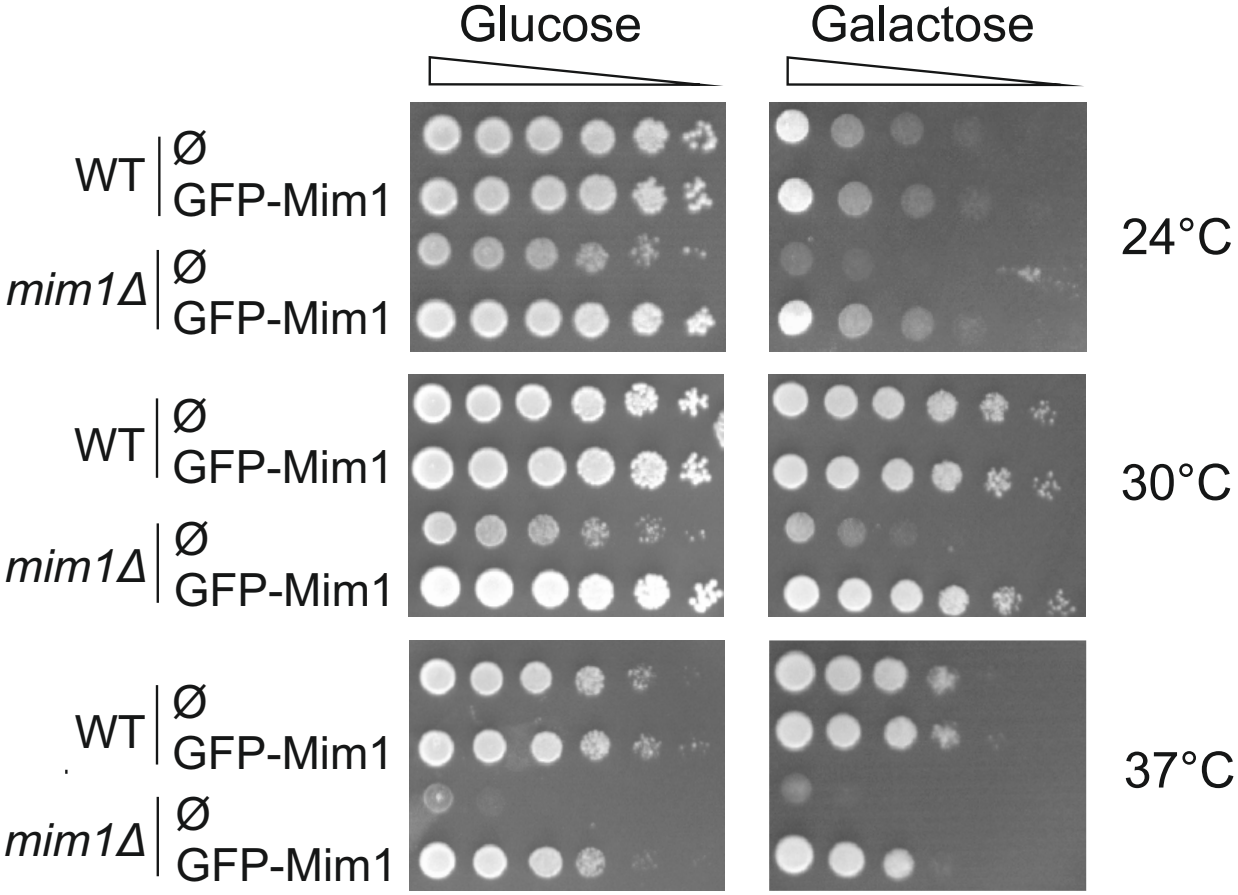
Growth assays assessing functionality of GFP-Mim1. WT and *mim1Δ* cells were transformed with either empty plasmid (Ø) or a plasmid encoding GFP-Mim1. Cells were spotted onto synthetic medium containing either glucose or galactose as carbon source and incubated at 24°C, 30°C, or 37°C.

**Supp Fig. S2.**
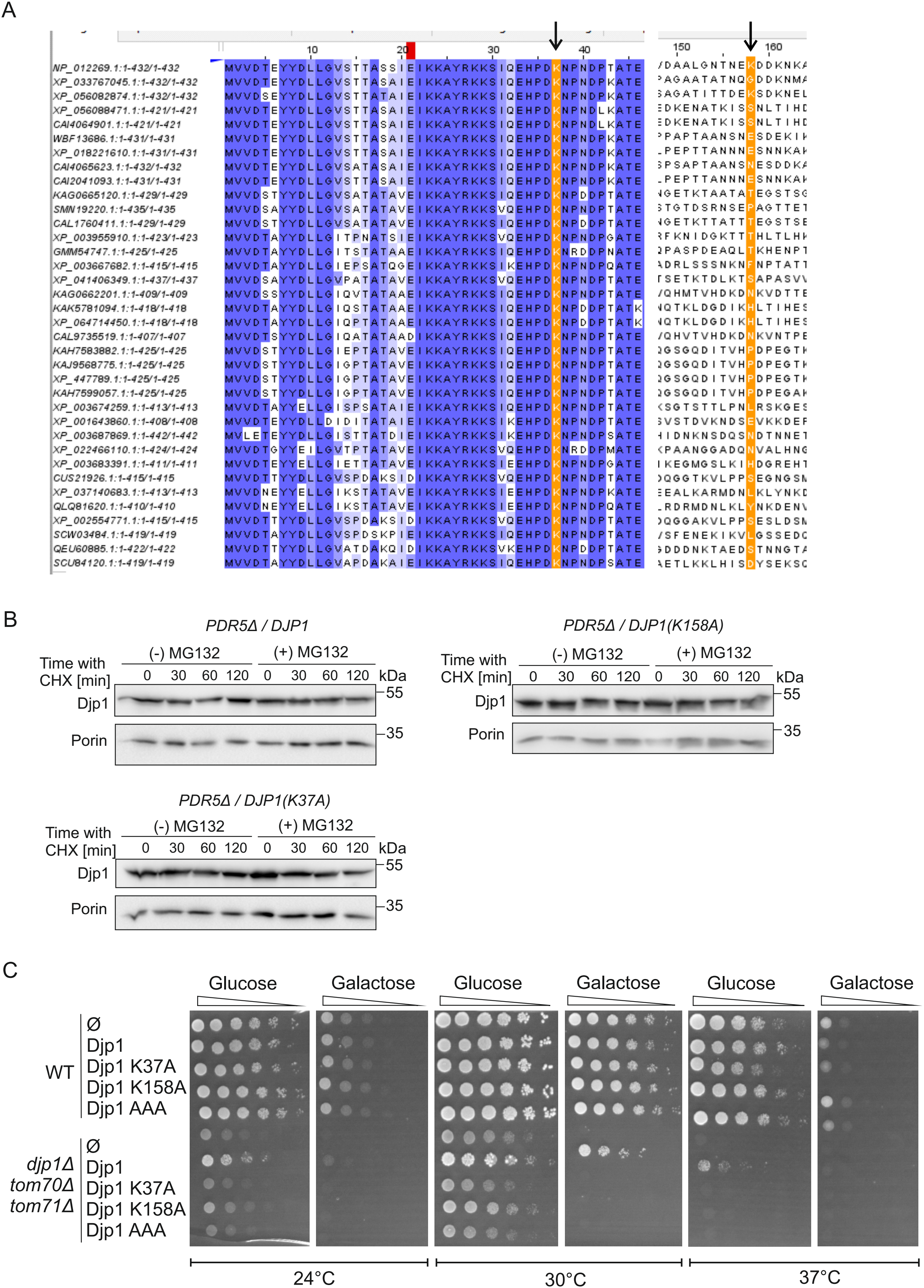
Analyzing Djp1 variants. **(A)** Multiple sequence alignment of Djp1 homologs from the indicated species. Conserved residues, including the HPD motif, are highlighted in blue. Lys37 (conserved) and Lys158 (not conserved) are indicated with an arrow and orange background. **(B)** CHX-chase analysis of the stability of the various Djp1 variants in the presence or absence of the proteasome inhibitor MG132. *PDR5* was deleted to prevent export of added MG132. Porin (yeast VDAC) served as a loading control. **(C)** Growth assays to test functionality of the indicated Djp1 variants. An empty plasmid (Ø) or a plasmid encoding the indicated Djp1 variant was transformed into either WT or the designated triple deletion cells. Cells were spotted onto medium containing either glucose or galactose as carbon source and incubated at 24°C, 30°C, or 37°C.

**Table S1:** Yeast strains used in this study.

| **Strain** | **Genotype** | **Source** |
|---|---|---|
| WT (W303α) | MATα leu2-3,112 trp1-1 can1-100 ura3-1 ade2-1 his3-11,15 | Lab stock |
| *djp1Δ* (W303α) | MATα leu2-3,112 trp1-1 can1-100 ura3-1 ade2-1 his3-11,15 DJP1::KAN | (Papić *et al.*, 2013) |
| *spf1Δ* (W303α) | MATα leu2-3,112 trp1-1 can1-100 ura3-1 ade2-1 SPF1::HIS3 | (Krumpe *et al.*, 2012) |
| *ema19Δ* (W303α) | MATα leu2-3,112 trp1-1 can1-100 ura3-1 ade2-1 his3-11,15 EMA19::NAT | This study |
| *djp1Δema19Δ* (W303α) | MATα leu2-3,112 trp1-1 can1-100 ura3-1 ade2-1 his3-11,15 DJP1::KAN, EMA19::NAT | This study |
| *spf1Δema19Δ* (W303α) | MATα leu2-3,112 trp1-1 can1-100 ura3-1 ade2-1 SPF1::HIS3, EMA19::NAT | This study |
| *djp1Δspf1Δ* (W303α) | MATα leu2-3,112 trp1-1 can1-100 ura3-1 ade2-1 DJP1::KAN, SPF1::NAT | This study |
| *Djp1 K37A* (W303α) | MATα leu2-3,112 trp1-1 can1-100 ura3-1 ade2-1 his3-11,15 DJP1 K37A | This study |
| *Djp1 K158A* (W303α) | MATα leu2-3,112 trp1-1 can1-100 ura3-1 ade2-1 his3-11,15 DJP1 K158A | This study |
| *pdr5Δ* (W303α) | MATα leu2-3,112 trp1-1 can1-100 ura3-1 ade2-1 PDR5::HIS3 | This study |
| *Djp1 K37A pdr5Δ* (W303α) | MATα leu2-3,112 trp1-1 can1-100 ura3-1 ade2-1 DJP1 K37A, PDR5::HIS3 | This study |
| *Djp1 K158A pdr5Δ* (W303α) | MATα leu2-3,112 trp1-1 can1-100 ura3-1 ade2-1 DJP1 K158A, PDR5::HIS3 | This study |
| WT (BY4741) | MATa his3Δ1 leu2Δ0 met15Δ0 ura3Δ0 | Lab stock |
| *ERADΔ* (BY4741) | Mata leu2Δ0 ura3Δ0 asi1::NAT doa10::HIS hrd1::KAN | kind gift of the Carvahlo lab |
| *djp1Δ* (BY4741) | MATa his3Δ1 leu2Δ0 met15Δ0 ura3Δ0 DJP1::KAN | Lab stock |
| *spf1Δ* (BY4741) | MATa his3Δ1 leu2Δ0 met15Δ0 ura3Δ0 SPF1::KAN | Lab stock |
| *djp1ΔERADΔ* (BY4741) | Mata leu2Δ0 ura3Δ0 asi1::NAT doa10::HIS hrd1::KAN DJP1::HYG | This study |
| *spf1ΔERADΔ* (BY4741) | Mata leu2Δ0 ura3Δ0 ASI1::NAT DOA10::HIS HRD1::KAN SPF1::HYG | This study |
| *djp1Δspf1Δhrd1Δ* (W303α) | MATα leu2-3,112 trp1-1 can1-100 ura3-1 ade2-1 his3-11,15 DJP1::KAN SPF1::NAT HRD1::HYG | This study |
| *djp1Δspf1Δdoa10Δ* (W303α) | MATα leu2-3,112 trp1-1 can1-100 ura3-1 ade2-1 his3-11,15 DJP1::KAN SPF1::NAT DOA10::HYG | This study |
| GPDpr-MIM2 | MATa leu2-3,112 trp1-1 can1-100 ura3-1 ade2-1 his3-11,15 GPDpr-MIM2::NAT | Lab stock |
| ADHp-GFP-Mim1 | Mata leu2Δ0 ura3Δ0 ADHp-GFP-Mim1::NAT | (Papić *et al.*, 2013) |
| Gal1p-Djp1ADHp-GFP-Mim1 | Mata leu2Δ0 ura3Δ0 ADHp-GFP-Mim1::NAT Gal1p-Djp1::KAN | (Papić *et al.*, 2013) |

**Table S2:**
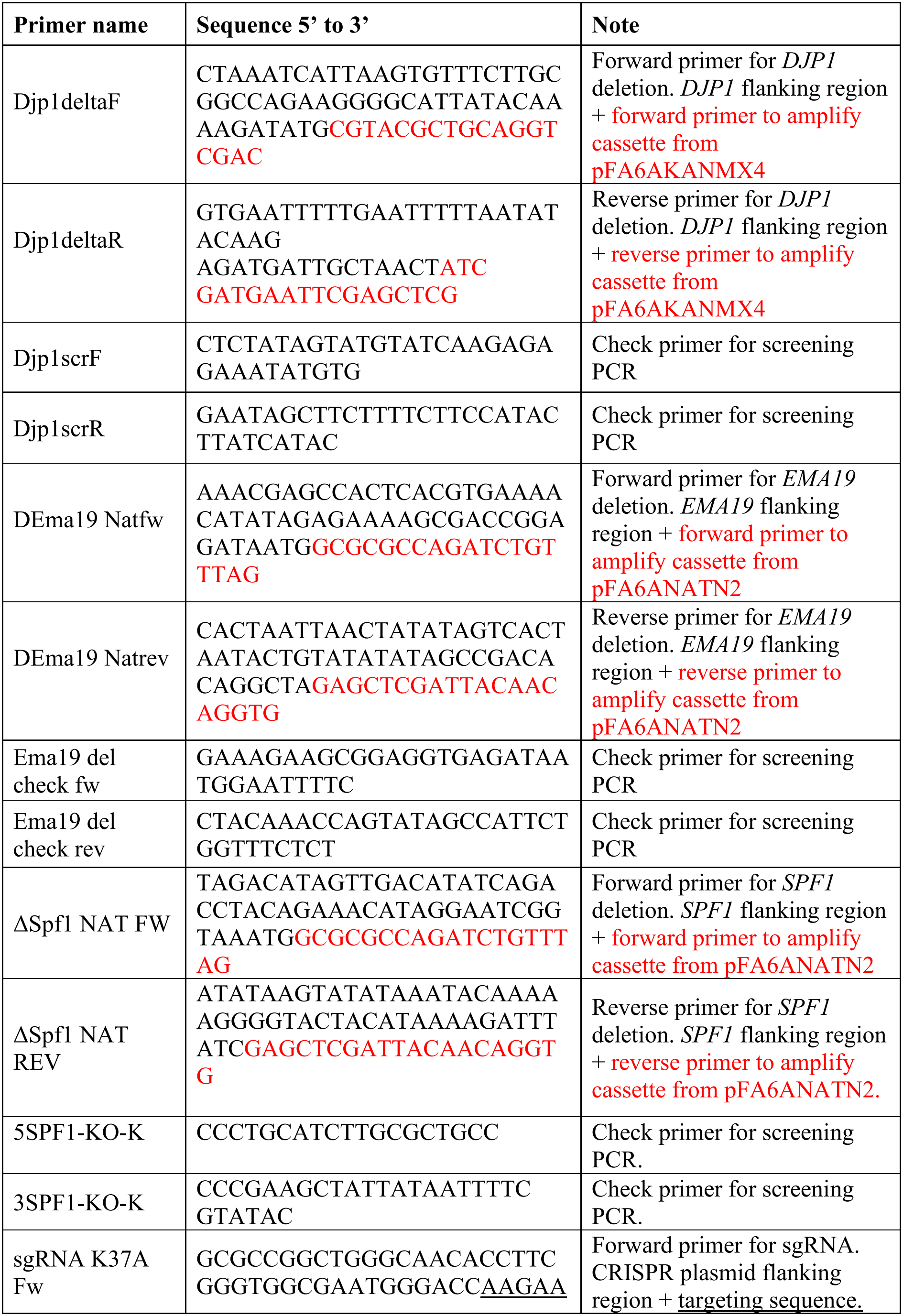
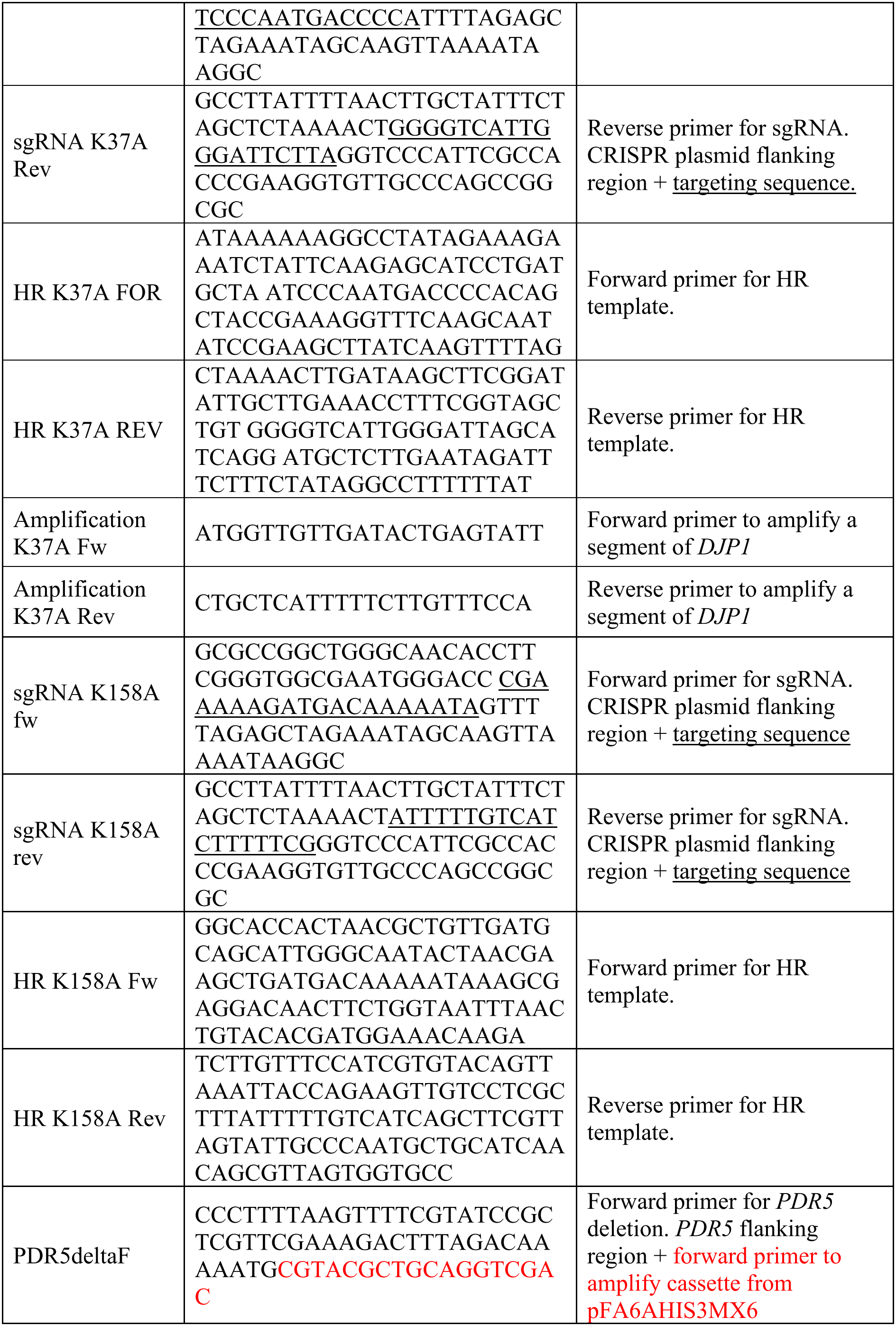
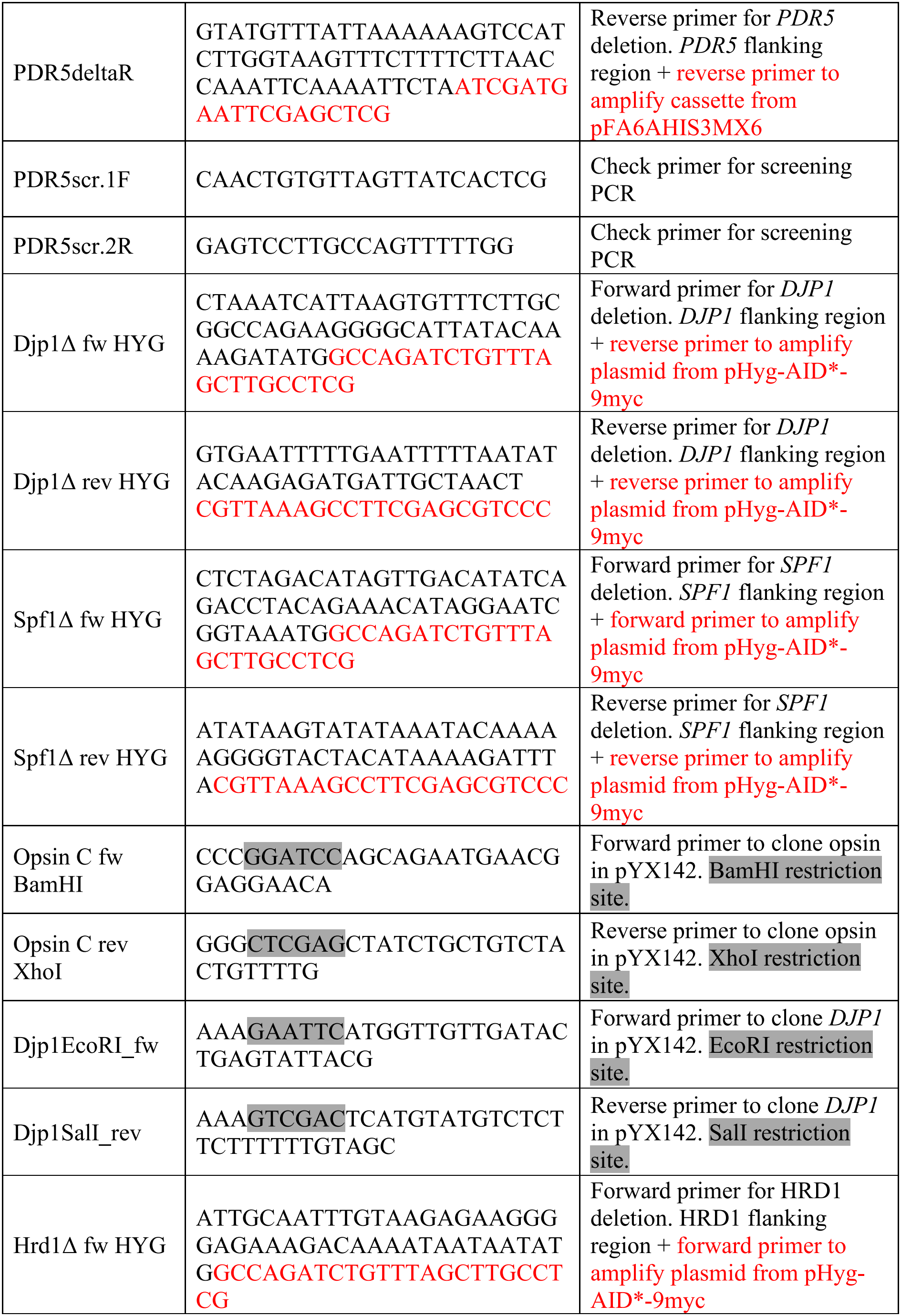
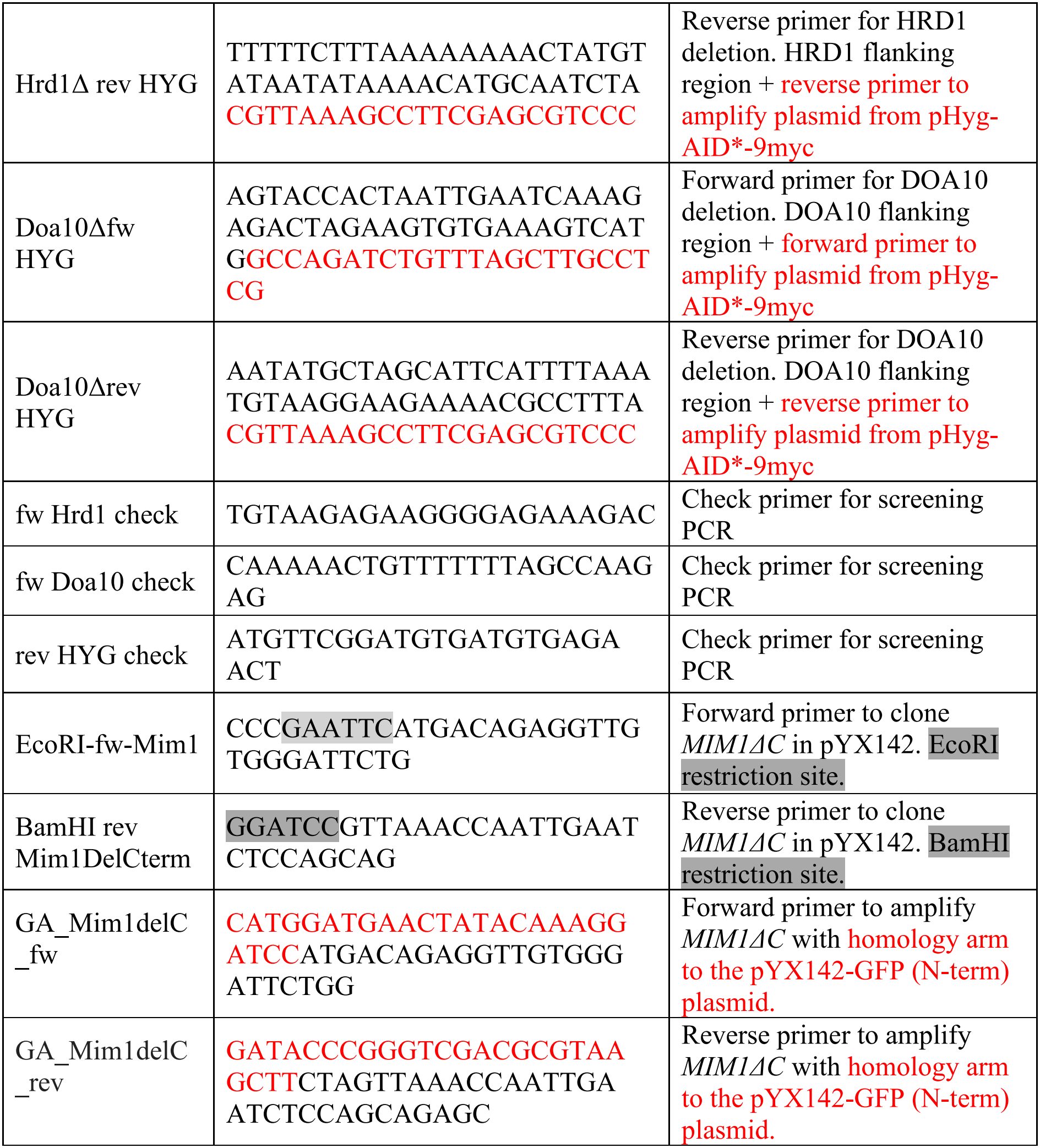
Primers used in this study.

**Table S3:**
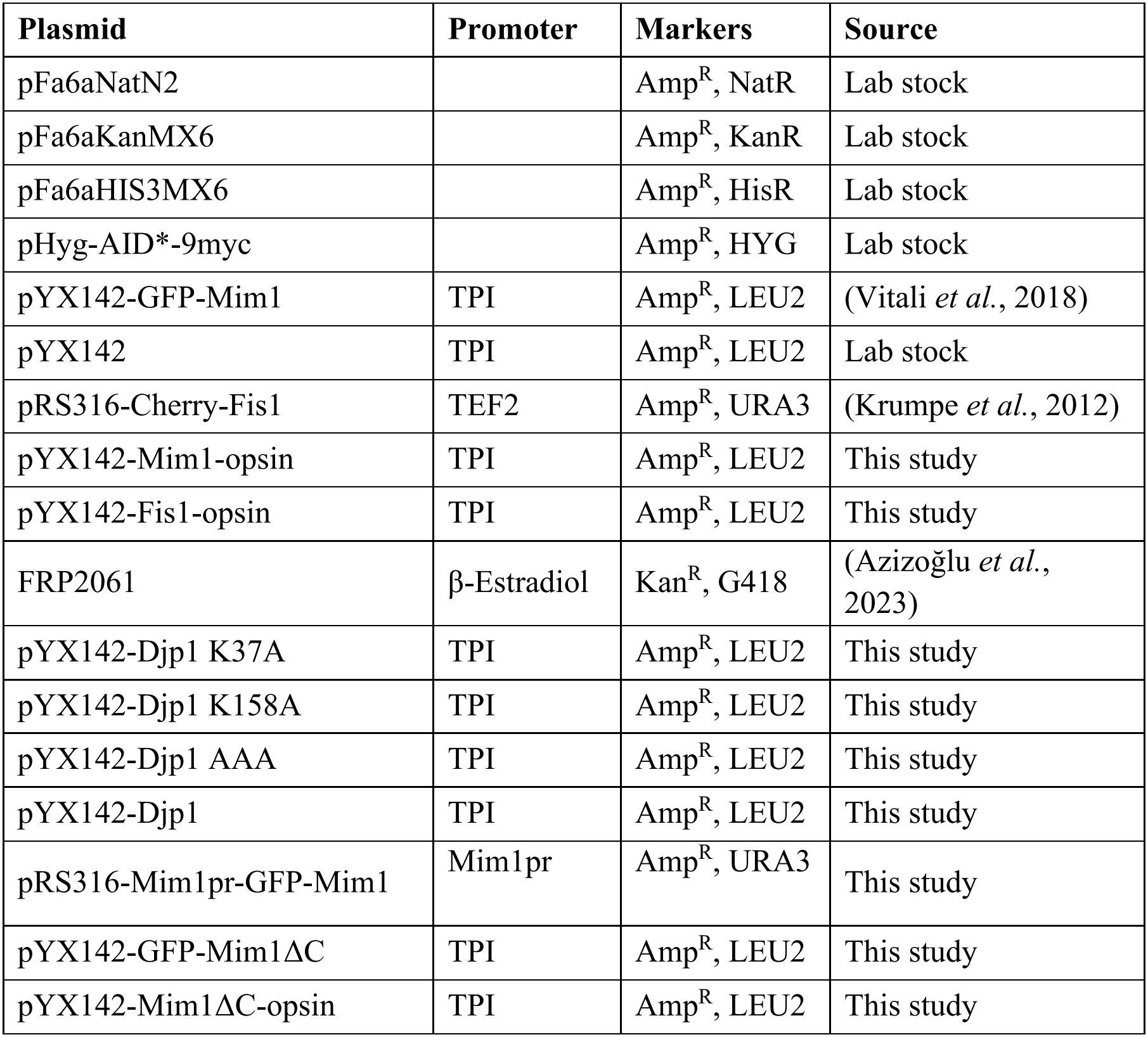
Plasmids used in this study.

**Table S4:**
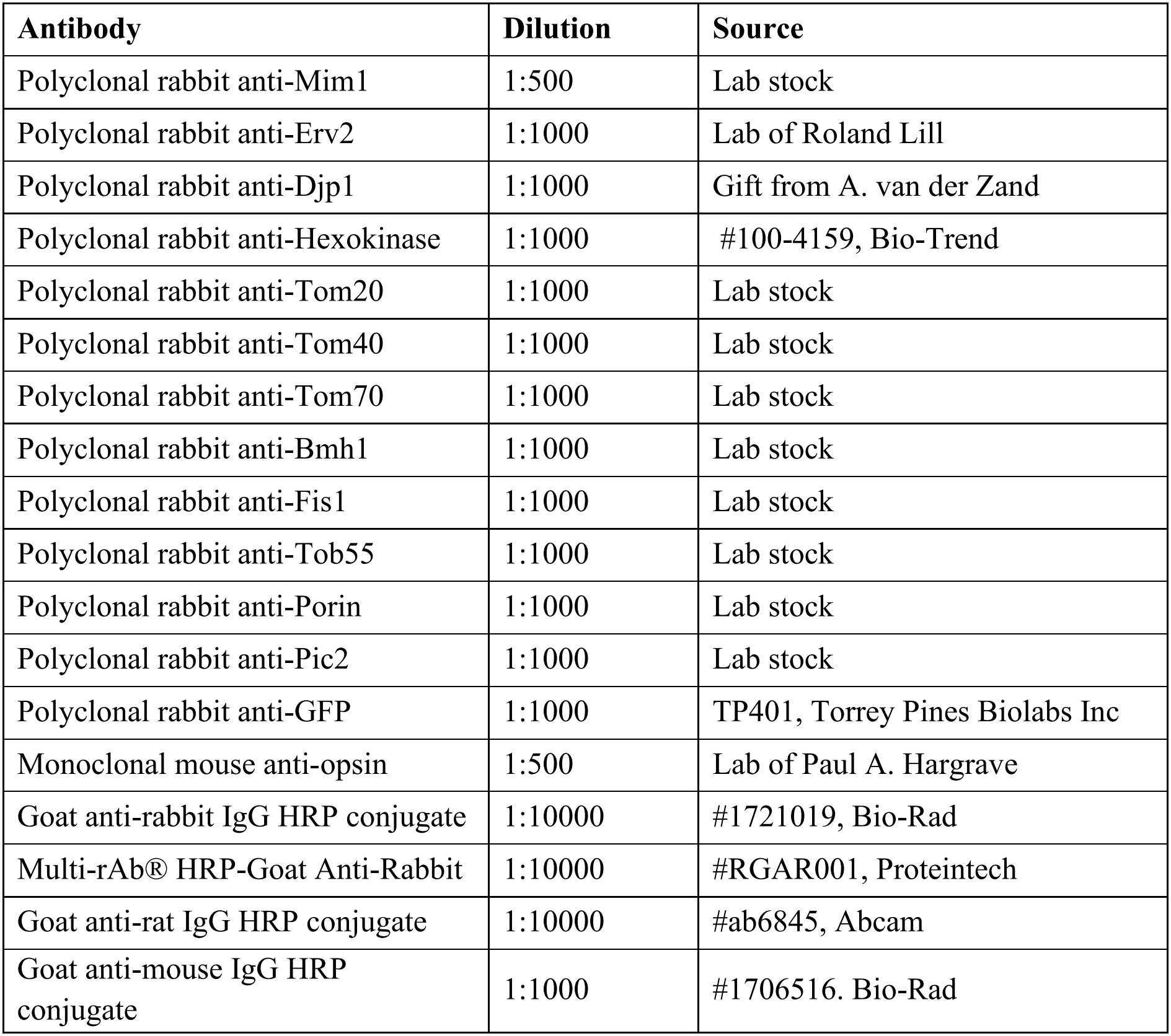
Antibodies used in this study.

